# A high-resolution metabolic atlas of developing and aging mouse brains

**DOI:** 10.64898/2026.12.26.776799

**Authors:** Zhanying Bi, Meng Ye, Fengting Jiang, Jun-Liszt Li, Di Yao, Qingjie Zhu, Miaoqing He, Miao Liu, Lingxiao ChaiHu, Ziyan Feng, Jianmin Zhang, Mo Hu, Zhifeng Yue, Woo-ping Ge

**Author notes:** To whom the correspondence should be addressed: Woo-ping Ge, Ph.D. (Lead contact), Chinese Institute for Brain Research, Beijing, Zhifeng Yue, Ph.D.

## Abstract

Metabolism is essential for brain function; however, regional heterogeneity of the brain’s metabolome and its dynamic changes during development and aging remain poorly understood. Here, we generated spatial metabolomic profiles of brains from newborn to aged mice. We analyzed 802 metabolic features and annotated 115 metabolites with high resolution across 650 brain regions. This three-dimensional atlas enables systematic characterization of metabolic phenotypes across the lifespan. Distinct subregional metabolic changes occurred during development and aging and were more pronounced in the brainstem, cerebrum, and cerebellum relative to the cerebral cortex and hippocampus. Hippocampal subregions showed highly coordinated metabolic alterations during aging. Multiple metabolite clusters, e.g., docosahexaenoic acid and PE (18:0/P-18:1), exhibited similar alteration patterns during aging. This whole-brain metabolomic atlas provides a reference framework for studying metabolic heterogeneity across the lifespan. The data are freely available as an interactive online resource (https://metabolismocean.org/brainatlas), enabling systematic exploration of region- and age-specific metabolic phenotypes.

## Introduction

Brain metabolism has a critical role in maintaining neurological function. Numerous metabolites including various neurotransmitters (glutamate, GABA, dopamine, etc.) exhibit high regional specificity^1,2^ and contribute to specialized activities in distinct brain regions^3^. Disrupted regulation of these metabolites can lead to neurological diseases. For example, dopamine, primarily synthesized in the substantia nigra and ventral tegmental area and released in the striatum^4–6^, is essential for motor control; its deficiency due to dopaminergic neuron loss is a hallmark of Parkinson’s disease and other motor dysfunctions^7–9^. Similarly, glutamatergic neurons are abundant in the cerebral cortex and hippocampus, where dysregulation of glutamatergic signaling—for example via excitotoxic mechanisms—has been implicated in neurodegenerative disorders (e.g., Alzheimer’s disease^10,11^), ischemic injury^12^, and epilepsy^13^, linking region-specific glutamate metabolism to disease vulnerability^14^. In addition, metabolites beyond neurotransmitters also contribute to regional susceptibility; for instance, perturbations in adenosine homeostasis have been associated with seizure generation and progression in epilepsy^15,16^.

Previous studies have made important contributions to murine brain metabolomics. For example, tissue homogenization approaches^17–20^ have enabled the identification of a broad spectrum of metabolites, providing foundational information on overall brain metabolism. Similarly, spatial metabolomic studies^18,21,22^ have successfully visualized localized metabolic patterns, highlighting the feasibility and potential of imaging-based approaches. Notably, the aging mouse brain metabolome atlas mapped the metabolites across 10 brain regions at stages from adolescence to old age^17^, offering valuable reference data for age-related metabolic changes. These studies provide an essential framework and demonstrate the feasibility of large-scale metabolomic profiling. However, they generally have macro-regional resolution, which limits the ability to resolve metabolic gradients within fine substructures or capture continuous spatiotemporal dynamics.

Integrating multi-omics datasets provides new perspectives on the spatial heterogeneity of brain function and a molecular foundation for investigating neurological disease mechanisms^23–25^. Advances in high-throughput sequencing and spatial transcriptomics have enabled construction of multi-omics maps covering the entire mouse brain^26–30^. These maps provide insights into the spatial distribution of gene expression^31–34^, epigenetic modifications^35^, and chromatin states^36^ across distinct brain regions. Spatial transcriptomics enables precise localization of gene expression patterns, whereas the integration of methylation and chromatin accessibility mapping further elucidates the epigenetic regulation of gene expression^26–30^. Spatial proteomics, using high-resolution MS, reveals the spatial expression patterns of proteins in tissue sections, shedding light on functional differences between neuronal and glial cell types^37,38^.

Despite rapid advances in these technologies, whole-brain spatial metabolomics with high resolution remains underdeveloped^39^. Technical challenges, including sample processing, the chemical diversity of metabolites, the complexity of metabolite identification, and limitations in sensitivity and spatial resolution, have hindered progress in this field^39^. Given the advances in spatial transcriptomics and proteomics, understanding the metabolic state and spatial heterogeneity of the brain has become an urgent priority in neuroscience. The emergence of matrix-assisted laser desorption/ionization mass spectrometry imaging (MALDI-MSI)^40,41^ has revolutionized the analysis of biological samples, enabling high-resolution imaging of tissue metabolites.

Here we used MALDI-MSI, in conjunction with Nissl staining and tissue section alignment with the Allen Brain Atlas (ABA)^42^, to generate a comprehensive whole-brain metabolomic dataset with high spatial resolution, covering neonatal, young adult, and aged stages in mice, providing a unique resource for studying brain development and aging.

## Results

### Metabolomic measurement of the whole brain using MALDI-MSI

To investigate the spatial heterogeneity of the metabolome across the whole brain throughout the lifespan, we collected and sectioned brains from mice at different ages. Specifically, we prepared 33 coronal and 8 sagittal sections from neonatal mice at postnatal day (P)4 (n = 3 mice), 56 coronal and 12 sagittal sections from young adult mice (P56, n = 3 mice), and 16 coronal and 7 sagittal sections from aged mice (P751–900, n = 3 mice). These sections were analyzed using MALDI-MSI with a spatial resolution of 100 × 100 μm^2^ per pixel to obtain spatial metabolomic profiles. The same brain sections used for MALDI-MSI were subsequently stained with Nissl staining, and high-resolution images were acquired for precise subregion registration. The microscopic images were co-registered with MALDI-MSI data, which contained 802 metabolite features, enabling metabolic characterization across different spatial locations during mouse brain development and aging (**Figure 1A**).

**Figure 1.**
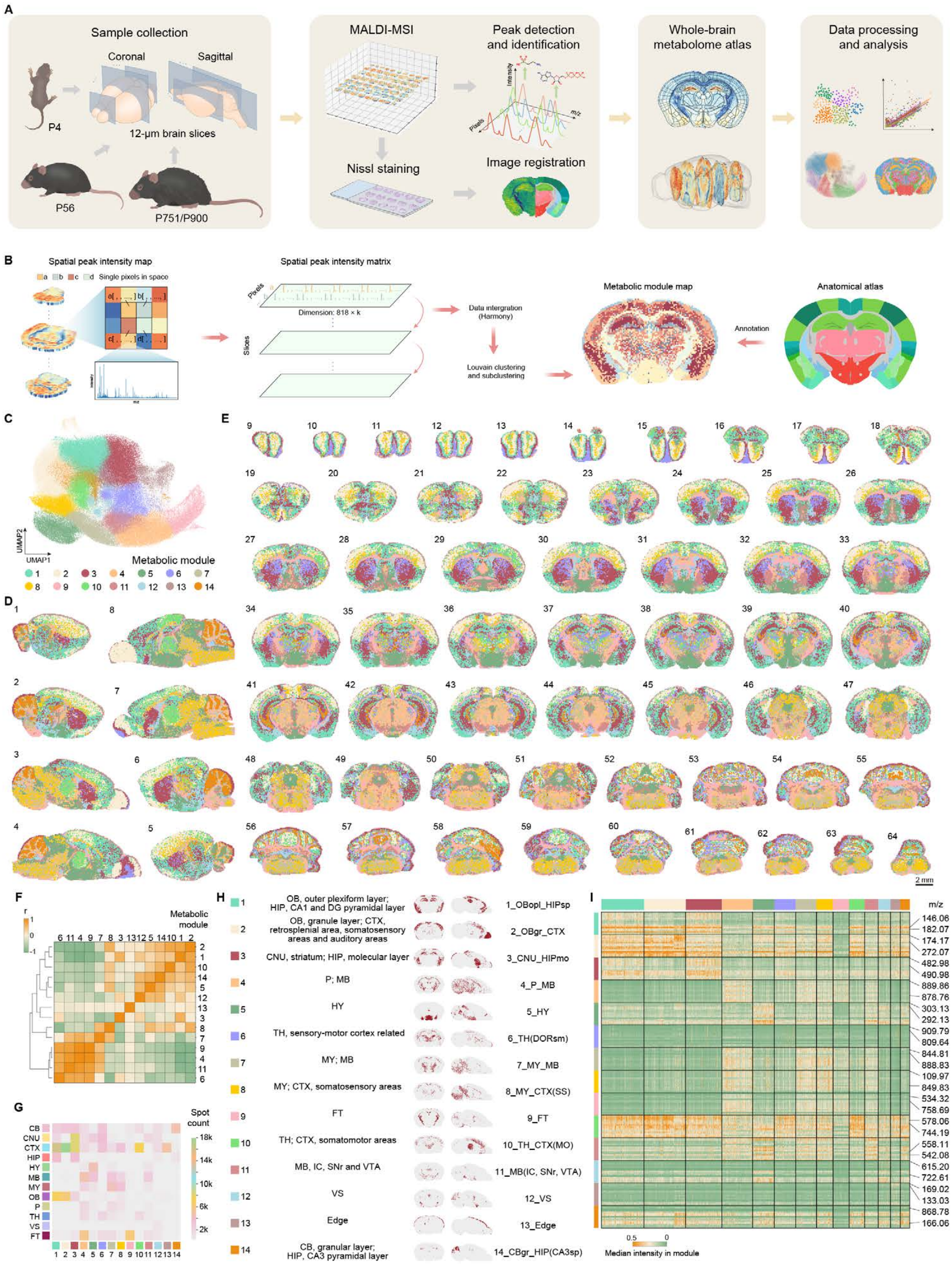
Construction of a whole-brain metabolic atlas and identification of large-scale metabolic modules. (A) Schematic of the strategy for creating the whole-brain metabolic atlas. Sagittal and coronal cryosections were obtained from liquid nitrogen–cooled whole brains of mice at three different ages (P4, P56, P751 and 900). These sections were scanned using MALDI-MSI. Metabolite features (i.e., peaks from MALDI) were extracted and identified for further analysis. The same batch of brain sections was subsequently subjected to Nissl staining for alignment and registration with the ABA^42^. (B) Schematic of clustering metabolic modules using MALDI-MSI data from a P56 mouse brain and alignment to the ABA. Local metabolite profiles were integrated and clustered into spatial metabolic modules using a community-detection approach (Louvain algorithm). MALDI-MSI images were then registered to the ABA. (C) Uniform Manifold Approximation and Projection (UMAP) visualization of 245,319 metabolic image pixels extracted from whole-brain MALDI-MSI data from P56 mice (56 coronal and 12 sagittal sections). Pixels were colored according to hierarchical clustering-defined metabolic modules. Clusters 1 to 14 represent the modules identified from these pixels. (**D–E**) Pixel cluster maps representing 14 metabolic modules in a P56 mouse brain. Sagittal slices (Nos. 1–8, **D**) from a whole P56 brain. Coronal slices (Nos. 9–64, **E**) from another P56 whole brain. Different colors indicate the pixels of different metabolic modules shown in (**C**). Also see demonstration of individual metabolic modules in Figures S1–S14. (F) Heatmap matrix of pairwise Pearson correlations between 14 metabolic modules from the P56 mouse brain. Correlations were calculated using the intensities of 802 detected features across all pixels within each module. The color scale represents correlation strength. (G) Heatmap showing the correspondence between the 12 anatomical brain regions and the 14 metabolic modules identified from MALDI-MSI data. The heatmap integrates both the relative proportions and spot counts of each module. (H) Spatial distribution of the 14 metabolic modules across anatomical regions. Example slices No. 37 (left) and No. 3 (right) illustrate the spatial localization of all modules. Module names are listed in the rightmost column for reference. Detailed maps for each module are provided in Figures S1–S14. Abbreviations here and throughout follow the ABA: CB, cerebellum; CNU, cerebral nuclei; CTX, cerebral cortex; DG, dentate gyrus; DORsm, sensory-motor cortex related; gr, granular layer; HIP, hippocampus; HY, hypothalamus; IC, inferior colliculus; MB, midbrain; mo, molecular layer; MO, somatomotor areas; MY, medulla; OB, olfactory bulb; opl, outer plexiform layer; P, pons; SNr, substantia nigra, reticular part; sp, pyramidal layer; SS, somatosensory areas; TH, thalamus; VS, ventricular systems; VTA, ventral tegmental area; FT, fiber tracts. (I) Heatmap displaying the top 15 most enriched metabolite features (signature features of each module) across different metabolic modules in young adult (P56) brains.

### Profiling metabolic heterogeneity across the whole brain

To systematically profile brain-wide metabolic heterogeneity, we treated each MALDI-MSI pixel (100 × 100 μm^2^, n = 245,319) from 56 coronal sections of P56 mice as an individual unit. Applying dimensionality reduction and clustering strategies commonly used in single-cell transcriptomics^43^, we identified 14 major metabolic clusters. Remarkably, these clusters corresponded to anatomically distinct brain regions (**Figures 1B–1E and S1–S14**).

Cluster 2 was primarily localized to the olfactory bulb and cerebral cortex and was characterized by enrichment of m/z 174.17 (argininic acid). In contrast, cluster 10 was enriched in the thalamus and somatomotor cortex, with elevated levels of m/z 744.19 (nicotinamide adenine dinucleotide phosphate, NADPH). These spatially distinct distributions highlight the presence of region-specific metabolic signatures and emphasize the spatial heterogeneity of the brain metabolome. Although the mouse brain has long been divided into hundreds of subregions based on anatomy^44^, gene expression^34,42,45^, and cell type^46–48^, our results demonstrate that metabolic features provide an additional and distinct dimension of regional heterogeneity.

To assess the similarities and differences among these 14 metabolic modules, we performed pairwise correlation analysis of the modules using Pearson’s correlation matrices (**Figure 1F**) and showed that spatially adjacent modules tended to cluster together. For instance, Module 7 and Module 8 showed a strong correlation, as both were predominantly localized in the medulla, a brain region essential for vital functions such as respiration, cardiovascular regulation, and basic reflexes^49^. Similarly, Module 9 and Module 6 were primarily associated with white matter, which is rich in neuronal axon fibers and myelination by oligodendrocytes^50^. However, we observed a negative correlation between Module 1 and Module 2, despite both being derived from the olfactory bulb, cerebral cortex, and hippocampus. Additionally, Module 9, which was predominantly associated with axon fiber tracts, showed distinct metabolic patterns as compared with Module 4 and Module 11, both of which were mainly localized in the midbrain. Whereas metabolic modules reflect anatomical organization, they also exhibit unique spatial patterns that diverge from traditional anatomical classifications.

### From clusters to metabolic modules: spatial organization and metabolite enrichment

To assess how anatomically defined brain regions correspond to metabolically distinct regions, we aligned the MALDI-imaged slices and Nissl-stained images with the ABA^42^. This alignment allowed us to assign anatomical regions to individual microregions (i.e., pixels) obtained from MALDI-MSI. Overall, the MALDI-MSI data were mapped to 12 major brain regions and 650 subregions across the entire brain, including the cerebellum (CB), cerebral nuclei (CNU), cerebral cortex (CTX), fiber tracts (FT), hippocampus (HIP), hypothalamus (HY), midbrain (MB), medulla (MY), olfactory bulb (OB), pons (P), thalamus (TH), and ventricular systems (VS). We further analyzed the metabolic correlations among these 12 anatomical regions in the adult mouse brain (**Figure S15**). The metabolomes of the brainstem (i.e., MB, MY, and P) and cerebellum were positively correlated, whereas the cerebrum (i.e., CTX, CNU, HIP and OB) and brainstem showed a strong negative correlation. These findings reflect the distinct functions of the cerebrum, brainstem, and cerebellum. Building on the clustering results, we defined 14 metabolic modules by grouping spatially adjacent and metabolically similar clusters and named them based on their anatomical alignment with the ABA (**Figures 1G, 1H and S16**). For example, Module 1 was primarily composed of the olfactory bulb outer plexiform layer (OBopl) and the hippocampal pyramidal layer (HIPsp), and was therefore designated as 1_OBopl_HIPsp. Some modules closely matched single anatomical structures, such as Module 5 (5_HY) and Module 9 (9_FT), whereas others spanned multiple regions, such as Module 7 (7_MY_MB) and Module 8 (8_MY_CTX(SS)), indicating potential functional networks linking the medulla, midbrain, and cortex. Finally, metabolite enrichment analysis revealed distinct molecular signatures for each module, including amino acid derivatives, redox cofactors, and lipids (**Figure 1I**). Thus, spatial metabolomics can delineate biologically distinct mesoscale modules that both recapitulate and extend classical anatomical boundaries.

### Identification of metabolic features and classification of annotated metabolites

To annotate metabolites in our MALDI-MSI data with high confidence, we performed tandem mass spectrometry (MS/MS) on regions of interest defined by the spatial enrichment of selected precursor ions. MS/MS spectra were all acquired using the same model of mass spectrometer operated in collision-induced dissociation (CID) mode. For each precursor ion, fragment spectra were obtained directly from tissue sections, from tissue spiked with candidate standard compounds, and from authentic standards analyzed under identical experimental conditions. Experimental MS/MS spectra were compared against reference spectra in MassBank^51^, the Human Metabolome Database (HMDB)^52^, and LIPID MAPS^53^. Candidate annotations were first filtered based on precursor m/z values, and then were further assessed by manual comparison of fragment ions, considering m/z tolerance (±0.5 Da), relative ion intensities, and characteristic fragmentation patterns. Metabolites showing the greatest degree of fragment ion overlap were assigned as the most probable identities. For selected metabolites such as glucose, citrate, and linoleic acid, annotation was validated by MS/MS of standard compounds, confirming spectral concordance. For precursor ions that could not be fragmented under MALDI conditions, complementary LC-MS/MS datasets from the same samples were used as references for annotation. Using this workflow, we confidently annotated 115 metabolites from 802 features, which included L-glutamic acid, adenosine triphosphate (ATP), adenosine, and creatine, spanning 26 chemical classes and 40 metabolic pathways (**Figures 2A and 2B**).

**Figure 2.**
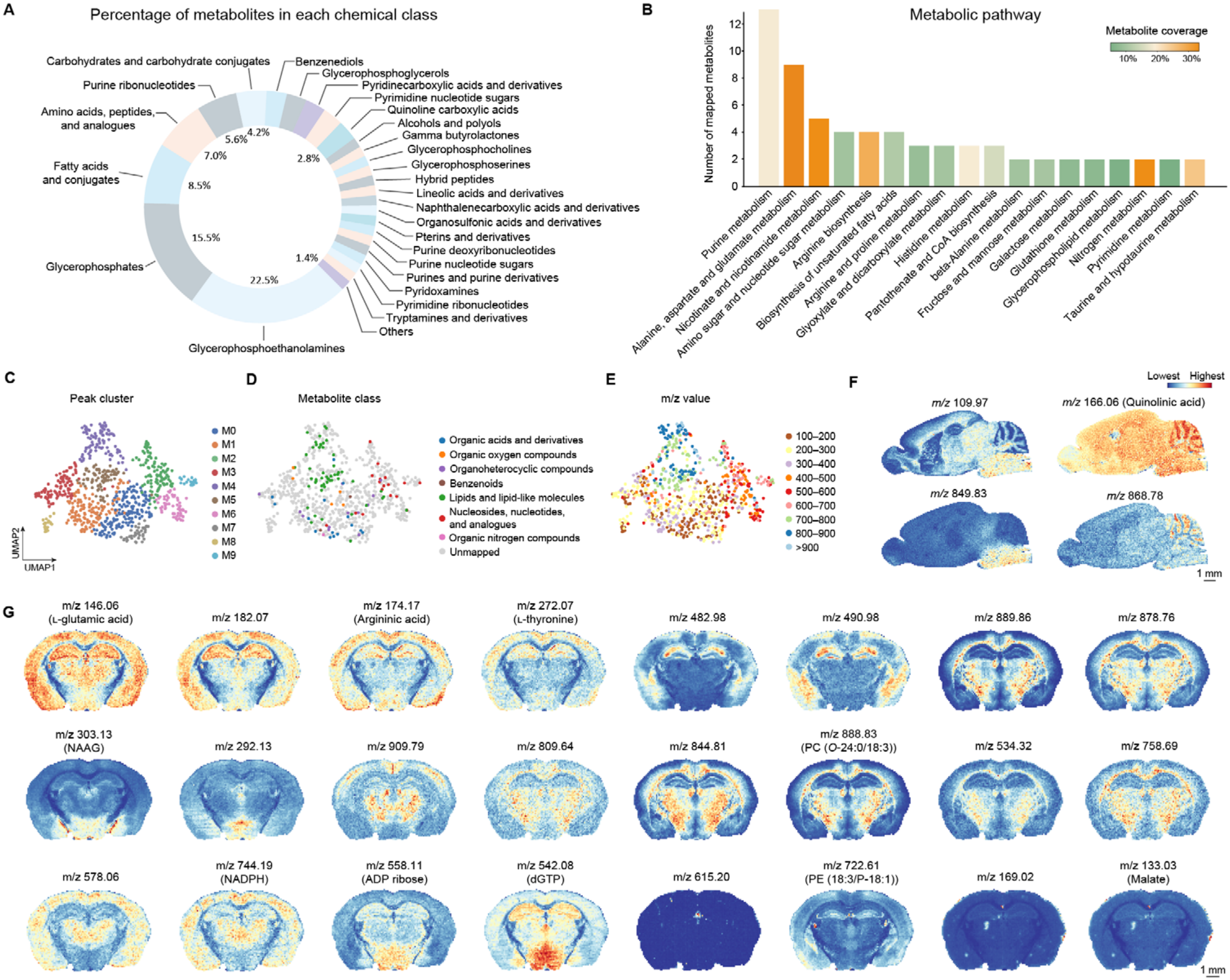
Annotation and classification of metabolites across the mouse brain. (A) Percentage of annotated metabolites (n = 115) within each chemical subclass, classified according to the HMDB classification scheme. (B) Number and coverage of annotated metabolites mapped to each MALDI-identified metabolic pathway. The top 18 pathways are shown out of a total of 40 pathways. (C) Hierarchical grouping of 802 metabolic features (modules M0–9) identified from MALDI-MSI of P56 mouse brains. A UMAP plot displays these features. (D) Distribution of the annotated metabolites of 802 metabolic features in clusters M0–9. Annotated metabolites were assigned to different pathways, as displayed on the UMAP plot. (E) Distribution of the annotated metabolites of 802 metabolic features in clusters M0–9. Annotated metabolites were assigned to different m/z zones (from m/z 100 to >900) and visualized on the UMAP plot. (F) Distribution of four different metabolite features from Figure 1I. The displayed m/z values include 109.97, 849.83 (module 8 enriched), 166.06 (quinolinic acid), and 868.78 (module 14 enriched) in a sagittal section (No. 7) obtained from MALDI-MSI at a resolution of 100 × 100 μm^2^ (pixel size) in a P56 mouse brain. (G) Distribution of 30 different metabolite features from Figure 1I in a representative brain section (No. 37) imaged as in (**F**). The displayed m/z values include 146.06 (L-glutamic acid), 182.07 (module 1 enriched), 174.17 (argininic acid), 272.07 (L-thyronine, module 2 enriched), 482.98, 490.98 (module 3 enriched), 889.86, 878.76 (module 4 enriched), 303.13 (NAAG), 292.13 (module 5 enriched), 909.79, 809.64 (module 6 enriched), 844.81, 888.83 (PC (*O*-24:0/18:3), module 7 enriched), 534.32, 758.69 (module 9 enriched), 578.06, 744.19 (NADPH, module 10 enriched), 558.11 (adenosine diphosphate ribose), 542.08 (dGTP, module 11 enriched), 615.20, 722.61 (PE (18:3/P-18:1), module 12 enriched), 169.02, and 133.03 (malate, module 13 enriched). For MALDI images here and throughout the figures, the color bar indicates pixel-wise feature intensities, mapped using the RdYlBu_r colormap (high intensity in red, intermediate in yellow, low in blue).

### Metabolite sub-clusters and enrichment in metabolic modules

To further investigate the characteristic distribution of metabolites in the adult mouse brain and their potential correlation with brain regions and metabolic pathways, we performed unsupervised clustering based on the spatial expression patterns of the 802 metabolic features in the P56 mouse brains, which divided these features into 10 sub-clusters (M0–9; **Figure 2C**). Notably, metabolites grouped by chemical class—such as lipids, lipid-like molecules, nucleosides, and nucleotides—co-localized into distinct clusters in the UMAP projection (**Figure 2D**). A strong clustering tendency was also observed for features sharing similar m/z ranges (**Figure 2E**). Two metabolites from the same cluster showed similar clustering patterns in the correlation heatmap (**Figure S17A**). These findings suggest that metabolites with similar chemical properties may display comparable distribution patterns throughout the brain. Brain subregions at the same hierarchical level tend to contain similar cell types^33^, which could explain why such regions often share common metabolic pathways that involve metabolites with similar chemical characteristics and molecular weights.

Distinct enrichment patterns of representative metabolites were observed across the 14 metabolic modules, providing molecular evidence of functional specialization (**Figures 2F and 2G**). For instance, m/z 146.06 (L-glutamic acid) was predominantly enriched in Module 1 (1_OBopl_HIPsp), which comprises the olfactory bulb outer plexiform layer and hippocampal superficial pyramidal layer, two regions associated with excitatory neurotransmission and synaptic plasticity^33,54,55^. MALDI imaging further revealed its high abundance in the cortex and cerebellum, consistent with previous reports^17^. Similarly, m/z 174.17 (argininic acid) was highly abundant in Module 2 (2_OBgr_CTX), corresponding to the olfactory bulb granule layer and cerebral cortex, suggesting involvement in nitrogen metabolism and urea cycle activity relevant to cortical excitability^56^. In Module 5 (5_HY), which includes hypothalamic areas, m/z 303.13 (*N*-acetyl-aspartyl-glutamate (NAAG)), a neuropeptide implicated in neurotransmission and neurodevelopment^57^, was specifically enriched. This indicates possible region-specific roles in hypothalamic signaling. Other examples include m/z 744.19 (nicotinamide adenine dinucleotide phosphate, NADPH) in Module 10 (10_TH_CTX(MO)), associated with redox homeostasis and lipid biosynthesis^58^; m/z 558.11 (adenosine diphosphate ribose), involved in energy metabolism and calcium signaling^59^, which was predominantly enriched in Module 11 (11_MB(IC, SNr, VTA)), i.e., the midbrain, as described previously^17^; m/z 722.61 (PE (18:3/P-18:1)) in Module 12 (12_VS), reflecting membrane lipid composition; and m/z 166.06 (quinolinic acid) in Module 14 (14_CBgr_HIP(CA3sp)), a neuroactive metabolite of the kynurenine pathway involved in excitotoxicity and neuroinflammation^60^. Together, our findings contribute additional metabolic evidence supporting the concept of brain regional specialization and highlight a modular organization of metabolite distribution that mirrors both structural and functional neuroanatomy. The top 15 most representative metabolites of each module can be found in the corresponding dataset.

Notably, lipid metabolites emerged as key distinguishing features between metabolic modules. All of the metabolite features enriched in Module 4 (4_P_MB) had m/z values >500 (n =15/15 metabolites, m/z values of >500 are known to be exclusively lipids for this sort of a metabolite analysis), and 93% of metabolites (n = 14/15) enriched in Module 9 (9_FT), respectively—were lipids (**Figure S17A**). As lipid metabolites primarily function in maintaining cell membrane integrity, participating in signaling pathways^61,62^, and supporting myelination—a process heavily dependent on complex lipids such as sphingomyelins and phosphatidylethanolamines^63^—the pronounced lipid enrichment in Module 4 likely reflects active myelin-associated metabolic processes in the pons and midbrain. These findings highlight the critical role of lipid metabolism in distinguishing metabolic modules and support its functional importance in shaping regional brain metabolic profiles.

### Spatial correlation of metabolites across the brain

To further investigate functional associations, we next examined correlations between metabolites across all brain pixels. Given that metabolites within the same biochemical pathway are functionally interconnected, it was not unexpected that metabolites belonging to the same pathway tended to exhibit highly coordinated spatial distributions. For example, a strong positive correlation (0.888) was observed between m/z 204.06 (xanthurenic acid) and m/z 166.06 (quinolinic acid), both part of the Tryptophan metabolism pathway (**Figure 3A**). Their correlation coefficients within the 14 metabolic modules were consistently high (>0.8; **Figure 3B**), and MALDI-MSI imaging confirmed their similar spatial distributions, with enrichment in Modules 1 and 14 (**Figures 3C and 3D**).

**Figure 3.**
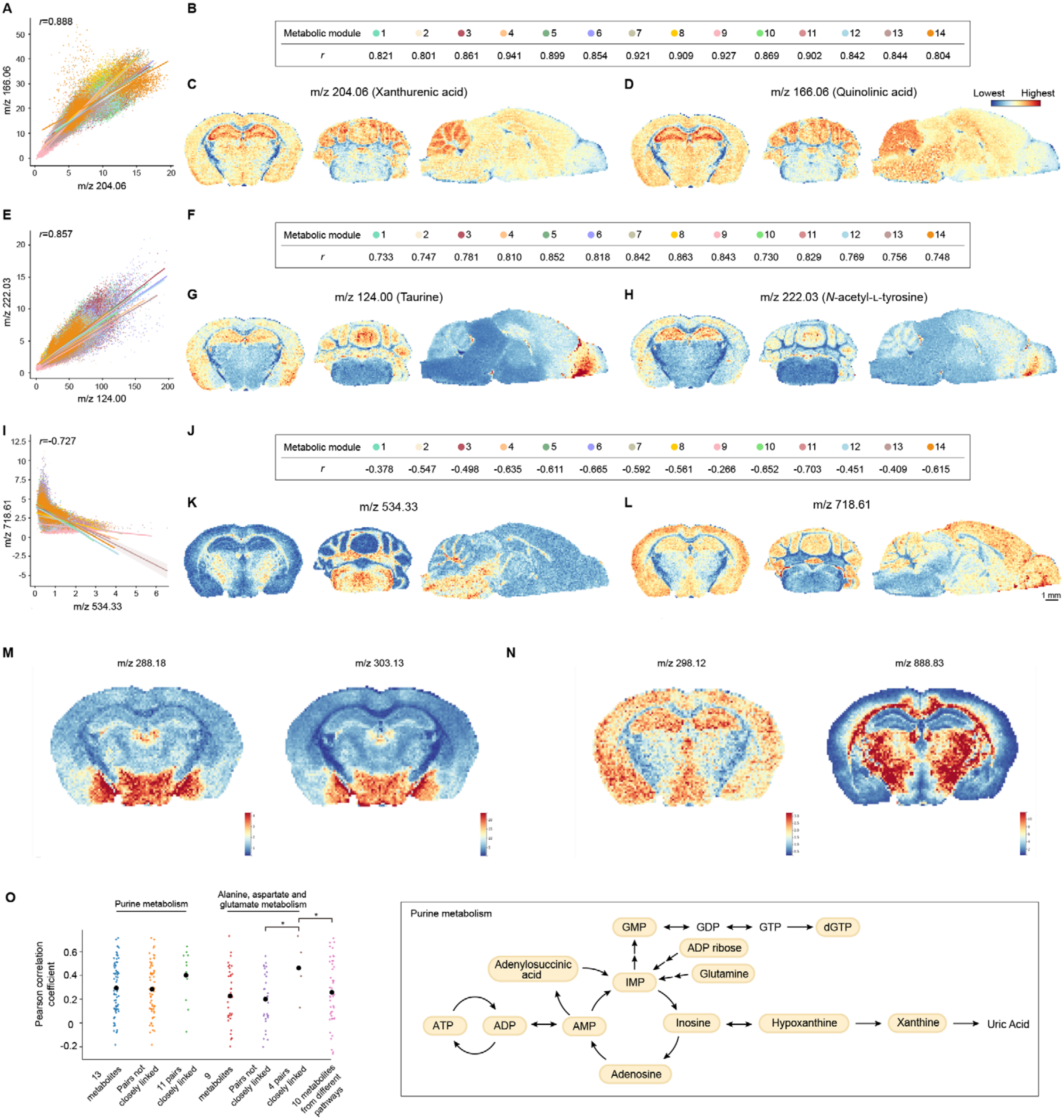
Spatial correlation patterns of metabolites across the whole brain. (**A, E, I**) Scatter plots of the correlation between (**A**) m/z 204.06 and m/z 166.06, (**E**) m/z 124.00 and m/z 222.03, and (**I**) m/z 534.33 and m/z 718.61 across all pixels (i.e., 245,319 microregions) of the P56 mouse brain MALDI-MSI dataset. Dots and lines are color-coded by metabolic modules as in **1C**. Pearson correlation coefficients are shown. (**B, F, J**) Pearson correlation coefficients (*r*-values) for (**B**) m/z 204.06 versus m/z 166.06, (**F**) m/z 124.00 and m/z 222.03, and (**J**) m/z 534.33 and m/z 718.61 in all pixels of the 14 metabolic modules. (**C–D, G–H, K–L**) Ion images showing the spatial distribution of (**C**) m/z 204.06 and (**D**) m/z 166.06, (**G**) m/z 124.00 and (**H**) m/z 222.03, and (**K**) m/z 534.33 and (**L**) m/z 718.61 in two coronal brain sections and one sagittal section. (**M, N**) MALDI-MSI visualizations of two (**M**) positively correlated metabolites, m/z 288.18 and m/z 303.13, and (**N**) negatively correlated metabolites, m/z 298.12 and m/z 888.83, on our website. (**O**) Pairwise correlations of metabolites within selected metabolic pathways in P56 mouse brains. Scatter plots show the distribution of Pearson correlation coefficients for a pair of metabolites in the Purine metabolism pathway (left) and Alanine, aspartate, and glutamate metabolism pathway (right). Each colored dot represents a metabolite pair; the black dot indicates the mean of correlations within each group. Categories include all metabolites within the pathway, metabolite pairs not closely linked, metabolite pairs closely linked, and metabolite pairs from different pathways. Unpaired two-sided Student’s *t*-tests: \**p* < 0.05. A simplified schematic of the Purine metabolism pathway is shown on the right. Metabolites connected by a single arrow are directly linked in the pathway, metabolites connected by multiple arrows are separated by intermediate steps, and metabolites highlighted with a yellow box are those identified in our database.

We next assessed correlation patterns across all 14 metabolic modules (**Figure S17B**). Interestingly, Module 9—which is predominantly localized in fiber tracts—had a significantly higher proportion of positively correlated metabolite pairs as compared with other modules. Thus, metabolic activities in white matter regions may exhibit lower metabolic diversity than those in gray matter regions. To further characterize metabolite interactions, we identified pairs showing strong positive correlations, such as m/z 124.00 (taurine) and m/z 222.03 (*N*-acetyl-L-tyrosine), which had an overall correlation of 0.857 (**Figure 3E**). Their correlation coefficients across all 14 metabolic modules exceeded 0.7 (**Figure 3F**), and their spatial distributions were highly similar, with enrichment in Modules 1, 2, and 3 (**Figures 3G and 3H**).

Conversely, we also identified metabolite pairs with strong negative correlations. For instance, m/z 534.33 and m/z 718.61 exhibited a robust negative correlation across the whole brain (**Figure 3I**). Notably, their correlation strengths varied substantially across different metabolic modules (**Figure 3J**), indicating that such metabolic interactions can be highly region dependent. MALDI-MSI further revealed complementary spatial distributions of these metabolites, with m/z 534.33 enriched in Modules 4, 7, and 8, and m/z 718.61 being notably depleted in these regions (**Figures 3K and 3L**). Additional examples included the strongly positive correlation between m/z 288.18 (neopterin) and m/z 303.13 (NAAG) (*r* = 0.930) and the negative correlation between m/z 298.12 (ᴅ-4′-phosphopantothenate) and m/z 888.83 (PC (*O*-24:0/18:3)) (*r* = –0.639) (**Figures 3M and 3N**). Interactive visualizations of these metabolite distributions are available on our website (https://metabolismocean.org/brainatlas). A global overview of the correlations between some annotated metabolites in the P56 mouse brain is shown in **Figure S17C**.

Having established representative examples of both positive and negative associations, we next asked whether such trends are also evident at the pathway level. Specifically, we hypothesized that metabolites participating in the same biochemical pathway would exhibit stronger correlations than those from unrelated pathways. We thus calculated pairwise correlations of metabolite distributions across all 245,319 pixels of the P56 mouse brains (**Figure 3O**). Within the Purine metabolism pathway, 13 metabolites showed overall positive correlations, with metabolite pairs that are biochemically closely linked exhibiting notably stronger spatial concordance (average *r* = 0.40) than non-linked pairs (average *r* = 0.28). A similar trend was observed in the Alanine, aspartate, and glutamate metabolism pathway, where closely linked metabolite pairs displayed significantly higher correlations than non-linked pairs. In contrast, metabolite pairs originating from different pathways showed significantly weaker correlations (average *r* = 0.26). Thus, spatial metabolite distribution reflects underlying biochemical connectivity with closely linked metabolites tending to co-localize within specific brain regions, thereby highlighting the modular organization of brain metabolism. Our analyses suggest that tightly correlated metabolite pairs—whether positively or negatively associated—are likely functionally connected, reflecting either co-regulation within shared pathways or reciprocal regulation across distinct ones. Systematic characterization of these correlation patterns may therefore provide insights into the biochemical logic of brain metabolism, although further experimental validation will be required to establish the underlying mechanisms.

### Metabolic characterization of the hippocampus in the young and adult mouse brains

We next compared the relative abundances of individual metabolites in the hippocampus as a whole with those in 11 other major anatomical brain regions in P56 mice. Several metabolites were significantly more abundant in the hippocampus (**Figures 4A and 4B**), including m/z 175.08, which was identified as ascorbic acid. This finding is consistent with a previous report indicating hippocampus-enriched ascorbic acid distribution^64^, and its high abundance was further confirmed by our LC-MS–based metabolomic analysis (**Figure S18**).

**Figure 4.**
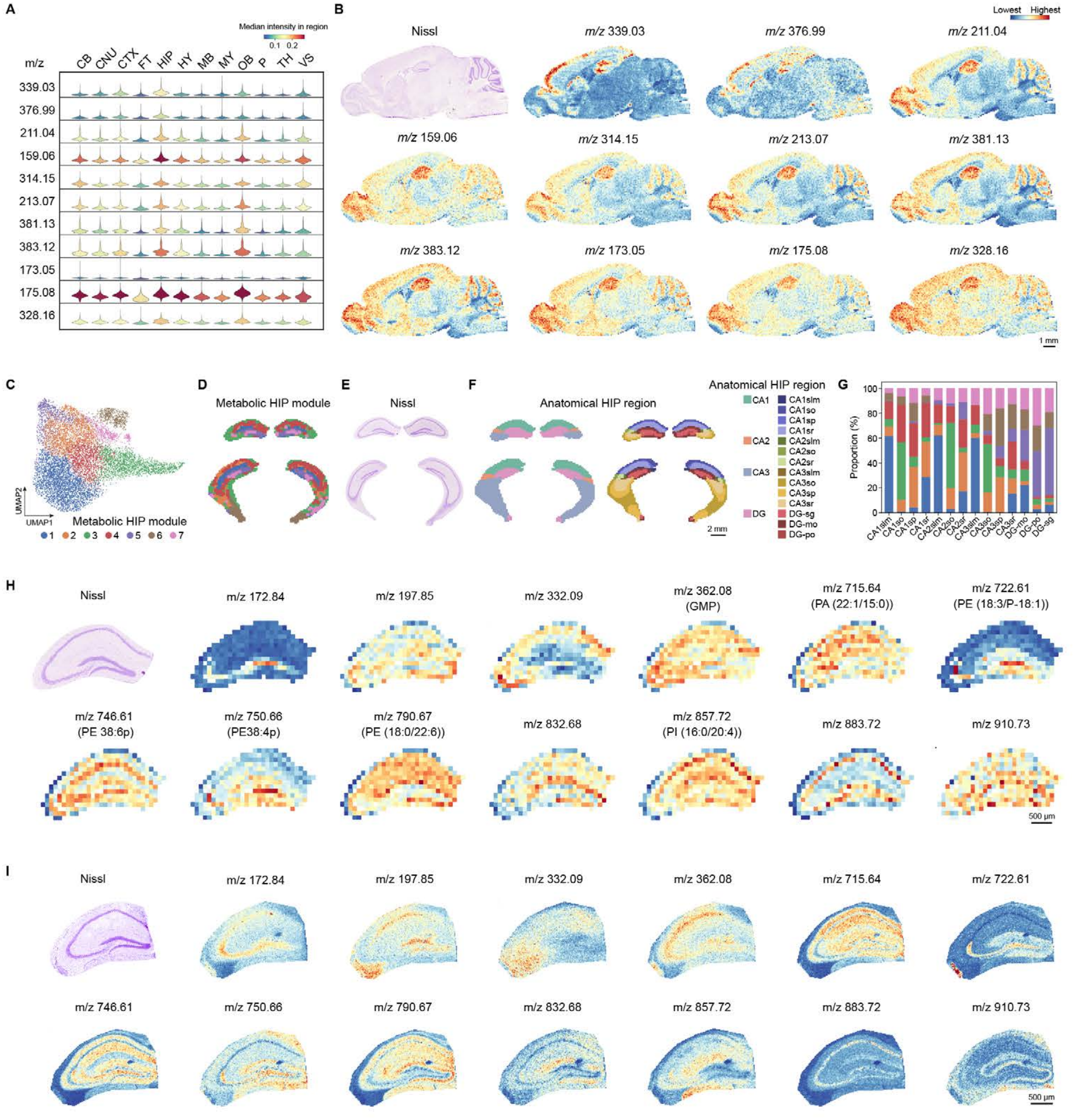
Characterization of metabolic heterogeneity in the subregions of the hippocampus of P56 mice. (**A**) Violin plots of metabolite features enriched in the hippocampus relative to 11 other anatomical regions. The color scale indicates the median intensity within each anatomical region. Annotated feature: m/z 175.08 (ascorbic acid). (**B**) Eleven representative metabolite features enriched in the hippocampus in (**A**) shown here by co-registration of Nissl-stained images and MALDI-MSI data from a P56 mouse brain. (**C**) UMAP analysis of metabolic heterogeneity in the hippocampus using 9,324 microregions (pixels) obtained from MALDI-MSI scans of P56 mouse brains. Microregions are color-coded into seven metabolic HIP modules defined by hierarchical clustering. (**D–F**) Two hippocampi from two representative coronal brain slices (No. 37 slice, upper panel, and No. 41 slice, lower panel), showing (**D**) pixel cluster maps of the spatial distribution of HIP modules, (E) Nissl-stained images, and (**F**) anatomical maps. Colors in (**D**) represent clusters 1–7 shown in (**C**). Colors in (**F**) indicate hippocampal subregions as defined in the key. DG, dentate gyrus; slm, stratum lacunosum-moleculare; so, stratum oriens; sp, pyramidal layer; sr, stratum radiatum; sg, granule cell layer; mo, molecular layer; po, polymorphic layer. (**G**) Bar plot illustrating the relative proportions of metabolic HIP modules in each hippocampal subregion, color-coded as in (**C**). (**H–I**) Co-registration of the images from Nissl staining and the images from MALDI-MSI at (**H**) 100 × 100–μm^2^ pixel resolution and (**I**) high resolution (20 × 20 μm^2^ pixel size) showing the differential distribution of selected metabolic features across hippocampal subregions in the P56 brain: m/z 362.08 (guanosine monophosphate (GMP)), m/z 715.64 (PA (22:1/15:0)), m/z 722.61 (PE (18:3/P-18:1)), m/z 746.61 (PE 38:6p), m/z 750.66 (PE38:4p), m/z 790.67 (PE (18:0/22:6)), and m/z 857.72 (PI (16:0/20:4)).

To examine metabolic heterogeneity within the hippocampus, we applied UMAP clustering to all hippocampal microregions (i.e., 11,592 pixels) imaged by MALDI-MSI and identified seven distinct metabolic submodules in the hippocampus (HIP-Module 1–7; **Figure 4C**). The spatial distribution of these submodules closely aligned with anatomically defined hippocampal regions (**Figures 4D–4G**). Metabolic submodules were regionally segregated. Specifically, HIP-Modules 1 and 3 were primarily localized between the stratum lacunosum-moleculare and stratum oriens of Ammon’s horn (CA1–3), HIP-Module 2 was enriched in the pyramidal cell layer and stratum radiatum, and HIP-Module 5 was primarily confined to the dentate gyrus. Our results are thus strongly indicative of metabolic specialization across hippocampal subfields.

Further examination of individual metabolic features revealed distinct spatial patterns. Metabolites such as m/z 172.84 and m/z 722.61 (PE (18:3/P-18:1)) were predominantly distributed in the polymorphic layer of the dentate gyrus and the pyramidal layer of CA3, corresponding to HIP-Modules 6 and 7, whereas m/z 197.85 was highly enriched in the granule cell layer of the dentate gyrus and the pyramidal layer of CA1, corresponding to HIP-Modules 2 and 5. Other lipid species also exhibited region-specific localization, including m/z 332.09 (HIP-Module 3 enriched), which was primarily found in CA3, and m/z 715.64 (PA (22:1/15:0)) (HIP-Module 4 enriched), which was enriched in the stratum oriens and stratum radiatum of CA1 as well as the molecular and polymorphic layers of the dentate gyrus. Similarly, m/z 746.61 (PE38:6p) was highly localized to the stratum oriens and stratum radiatum of Ammon’s horn, with additional enrichment in the molecular and polymorphic layers of the dentate gyrus (**Figure 4H**). To further validate these observations, we performed higher-resolution (20 × 20 μm**^2^**, as compared with 100 × 100 μm**^2^**) MALDI-MSI imaging, which confirmed the regional specificity of these metabolites within the hippocampus (**Figure 4I**). These results suggest that distinct metabolic activities across the subregions of the hippocampus may underlie its functional specialization.

### Metabolic properties of the newborn mouse brain

To investigate region-specific metabolic organization during postnatal brain development, we segmented the neonatal (P4) mouse brain (for which a canonical Allen Brain Atlas parcellation is not available) into 12 anatomical subregions (**Figure S19**). This segmentation is directly aligned with the 12 regions analyzed in the P56 brain to ensure comparability. Correlation analysis of metabolic features among these regions revealed similarities and differences between the developing and adult (P56) brain. Consistent with our observations in adults, hypothalamus and brainstem regions— including the pons, medulla, midbrain, and—showed strong positive correlations with one another but negative correlations with the thalamus (**Figure 5A**). In contrast, correlations among cerebral regions such as the cortex and hippocampus appeared diffuse and lacked the sharply defined clustering observed in adults (**Figures 5A and Figure S15B**), indicating that increasing metabolic specificity in the cerebrum accompanies functional specialization during maturation.

**Figure 5.**
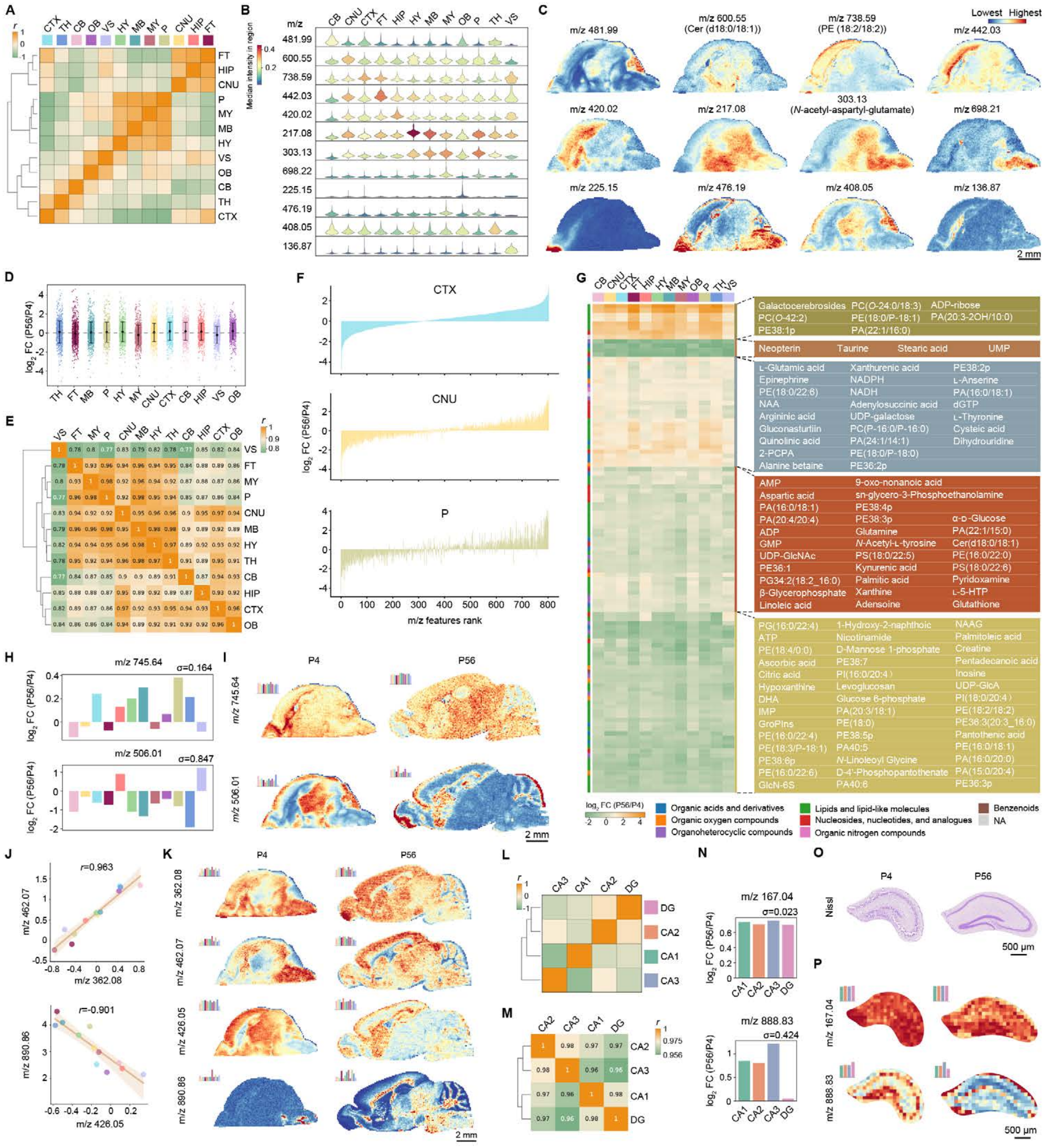
Characterization of metabolic alterations in the whole brain during development. (A) Heatmap of pairwise Pearson correlations between main anatomical regions in the P4 mouse brain. Correlations were calculated using the intensities of 802 detected features across all pixels within each region. (B) Violin plots of signature metabolite features differentially distributed across the main anatomical regions in the P4 mouse brain: m/z 600.55 (Cer (d18:0/18:1)), m/z 738.59 (PE (18:2/18:2)), and m/z 303.13 (NAAG). Color represents the average intensity of the feature. (C) MALDI images of the same metabolite features shown in (B), obtained from MALDI of a representative P4 brain sagittal section (No. 3). Scanning resolution: 100 × 100 μm^2^ per pixel (microregion). (D) Jitter plot of log_2_ FC in peak intensities between P56 and P4 mice, with brain regions ordered by variance across all metabolites. Dots are color-coded by 12 anatomical regions as in (**A**); black dots with error bars indicate mean ± standard deviation (SD). (E) Heatmap of pairwise Pearson correlations between log_2_ FC in metabolite intensities for 802 detected features across brain regions between P56 and P4 mice. Higher correlations are shown in orange, lower in green. (F) Bar plots of log_2_ FC for the average metabolite intensities in the cerebral cortex (CTX), cerebral nuclei (CNU), and pons (P) between P56 and P4 mice. The 802 detected features (*x* axis) are ranked from lowest to highest FC for levels in the cortex. The same ranking order is applied to the cerebral nuclei and pons for comparison. (G) Heatmap of log_2_ FC for 115 annotated metabolites in 12 anatomical brain regions between P56 and P4 mice. Metabolites were categorized based on chemical classes using the HMDB classification scheme. Color represents the log_2_ FC of the metabolites. (H) Bar plots of data from (**G**) for m/z 745.64 (PG 34:2 (16:0/18:2)) and m/z 506.01 (adenosine triphosphate (ATP)). σ, standard deviations (SD): 0.164 and 0.847, respectively. Bars are color-coded by different brain regions as in (**A**). (I) MALDI images of m/z 745.64 and m/z 506.01 at 100 × 100 μm^2^ resolution in P4 and P56 brains. Insets (top left of each image) show bar plots of average metabolite intensities across 12 brain regions, color-coded as in (**A**). (J) Correlation plots of log_2_ FC in the intensities of a pair of metabolites across 12 brain anatomical regions between P4 and P56 mice: m/z 362.08 (GMP) vs. m/z 462.07 (adenylosuccinic acid) and m/z 426.05 (ADP) vs. m/z 890.86 (PC (*O*-42:2)). Pearson correlation coefficients (*r*): 0.963 and −0.901, respectively. (K) MALDI images showing the distribution of m/z 362.08, m/z 462.07, m/z 426.05, and m/z 890.86 at a resolution of 100 × 100 μm^2^ per pixel in P4 (No. 3) and P56 (No. 7) brains. Insets (top left of each image) show bar plots of average metabolite intensities across 12 brain regions, color-coded as in (**A**). (L) Heatmap of pairwise Pearson correlations between four hippocampal subregions—CA1 (Ammon’s horn field CA1), CA2 (Ammon’s horn field CA2), CA3 (Ammon’s horn field CA3), and the DG—in P4 mice. Correlations were calculated using the intensities of 802 detected features across all pixels within each subregion. (M) Heatmap of pairwise Pearson correlations of developmental metabolic changes across the four hippocampal subregions. Correlations were calculated using log_2_ FC (P56 vs. P4) of average intensities for 802 detected features within each subregion. (N) Bar plots of log_2_ FC for the average intensities of m/z 167.04 (pyridoxamine) and m/z 888.83 (PC (O-24:0/18:3)) in four hippocampal subregions between P56 and P4 mice. Standard deviations: 0.023 and 0.424, respectively. σ, standard deviations. Bars are color-coded by hippocampal subregion, color-coded as in (**L**). (**O–P**) Nissl staining (**O**) of the hippocampus in P4 (No. 23) and P56 (No. 37) mice used to generate MALDI images (**P**) illustrating the distribution of m/z 167.04 (top) and m/z 888.83 (bottom) at a resolution of 100 × 100 μm² per pixel in P4 (left) and P56 (right) hippocampi. Insets (top left of each image) show bar plots of average metabolite intensities across four hippocampal subregions, color-coded as in (**L**). The color scale represents strength. Higher correlations (**A, E, L, M**) or log_2_FC (**G**) are shown in orange, and lower in green.

Featured metabolites in each brain region were identified by comparing the relative abundances of individual metabolites across 12 anatomical regions of the neonatal brain (**Figures 5B and 5C**). Notably, m/z 600.55 (Cer(d18:0/18:1)) was predominantly enriched in the cerebral nuclei, suggesting active lipid metabolism in this region. Similarly, m/z 738.59 (PE (18:2/18:2)) exhibited preferential enrichment in the cerebral cortex, whereas m/z 303.13 (NAAG) was highly abundant in the brainstem, particularly in the midbrain. Given the well-documented association of NAAG with synaptic function^65^—and considering that mice undergo a period of extensive synaptogenesis during the first two postnatal weeks^66^—its region-specific enrichment may reflect active synapse formation during early brain development. The distinct metabolic profiles observed across different brain regions underscore the remarkable spatial specificity of metabolism in the neonatal developing mouse brain.

### Alterations of the metabolome across the brain during development

We then quantified the mean abundance of all detected metabolite features across 12 anatomically defined brain regions and compared their relative levels between neonatal (P4) and young adult (P56) mice. To quantify region-specific developmental dynamics, we computed the fold change (FC) of P56/P4 for each metabolite across 12 brain regions and calculated the standard deviation (SD) of these values. Metabolites with SD > 0.5 (n = 68) were classified as region-specific, reflecting substantial developmental alterations in the brain. Among all regions, the thalamus and fiber tracts exhibited the most pronounced alterations of metabolite abundance, with 69 and 66 metabolite features, respectively, showing absolute log_2_ FC ≥ 2 (**Figure 5D**). In contrast, the olfactory bulb displayed fewer large-scale changes, with only 24 such features altered substantially. These findings suggest that postnatal metabolic remodeling is highly variable across different brain regions.

To assess whether some brain regions undergo synchronized metabolic transitions, we analyzed the correlations of developmental changes across different brain regions. Strong positive correlations emerged among the cortex, hippocampus, olfactory bulb, and brainstem, suggesting that large, functionally related structures undergo coordinated metabolic transitions during brain maturation (**Figure 5E**). Visualization of metabolite changes within the cortex, cerebral nuclei, and pons further illustrated the degree of synchrony and variability in metabolic remodeling across brain regions (**Figure 5F**). A heatmap of developmental changes across all annotated metabolites showed that most metabolites followed consistent trajectories across brain regions (**Figure 5G**). For example, m/z 728.65 (PE (18:0/P-18:1)) was significantly elevated in all regions (log_2_ FC, 1.82–3.51), aligning with a previous study that reported similar increases in 3- and 6-week-old mice^17^. We identified additional neuro-metabolites exhibiting similar trends, such as m/z 124.00 (taurine), which showed a uniform decline across all brain areas, consistent with its known decrease from neonatal to adult stages^17^. Conversely others, such as m/z 745.64, remained relatively stable. Interestingly, m/z 506.01 (adenosine triphosphate, ATP) showed a decline in abundance in the thalamus, midbrain, and cerebellum but a slight increase in the ventricular systems and hippocampus (**Figures 5G–5I**).

Further analysis revealed strong positive correlations in developmental changes between certain metabolite pairs across brain regions. For instance, m/z 362.08 (guanosine monophosphate, GMP) and m/z 462.07 (adenylosuccinic acid) exhibited a high correlation (*r* = 0.963), suggesting a highly synchronized metabolic shift in both metabolites. In contrast, other metabolites displayed strong negative correlations, such as m/z 426.05 (adenosine diphosphate, ADP) and m/z 890.86 (PC (*O*-42:2)), which showed an inverse relationship and regionally heterogeneous metabolic dynamics (**Figures 5J and 5K**). These findings underscore the complexity of metabolic interactions during brain development.

We next segmented the neonatal mouse hippocampus into four regions: CA1, CA2, CA3, and the dentate gyrus (DG). Correlation analysis revealed pronounced metabolic heterogeneity among these subfields, with CA2 showing a positive correlation with DG, whereas CA1 was negatively correlated with CA3 (**Figure 5L**). In contrast, for developmental changes from P4 to P56, all four hippocampal subregions (CA1–CA3 and DG) exhibited highly correlated metabolic changes (**Figure 5M**). During postnatal development, some metabolite features showed synchronized changes across hippocampal subregions, such as m/z 167.04 (pyridoxamine), whereas others, such as m/z 888.83 (PC (*O*-24:0/18:3)), exhibited high variability (**Figures 5N–5P**).

### Whole-brain metabolic alterations during aging

We then compared the abundance of metabolites in different subregions of the brain between young adult (P56) and aged mice (P751 and P900). We first spatially registered the metabolomic data from aged mice to the ABA (**Figure S20**), using the same registration pipeline previously applied to young adult (P56) mice. This enabled anatomically consistent comparisons across different stages. Using this standardized spatial framework, we compared metabolite abundances across different brain sub-regions between young adult and aged mice. Using a similar analytical approach to that used for the neonatal brain, we calculated the average abundance ratios (aged/young adult) for each metabolite within each brain region. Overall correlation analyses revealed that most brain regions retained highly conserved metabolic alteration patterns during aging, with a notable shift between the cerebellum and cerebrum: these two regions shifted from a negative correlation in early adulthood to a positive correlation in aged mice (**Figure 6A and Figure S15B**). The degree of variability in metabolic changes in the aged mouse brain varied substantially across brain regions. The most pronounced alterations were observed in the midbrain and pons, whereas the cerebellum and ventricular systems displayed relatively minor changes (**Figure 6B**). Correlation analysis of metabolic changes across brain regions revealed that nearly all regions exhibited generally synchronized alterations with aging. However, the degree of coordination varied regionally. Specifically, the cerebrum and brainstem displayed highly coordinated metabolic shifts during aging, whereas synchronization was markedly weaker between the pons and other regions, particularly the olfactory bulb and ventricular systems (**Figures 6C and 6D**).

**Figure 6.**
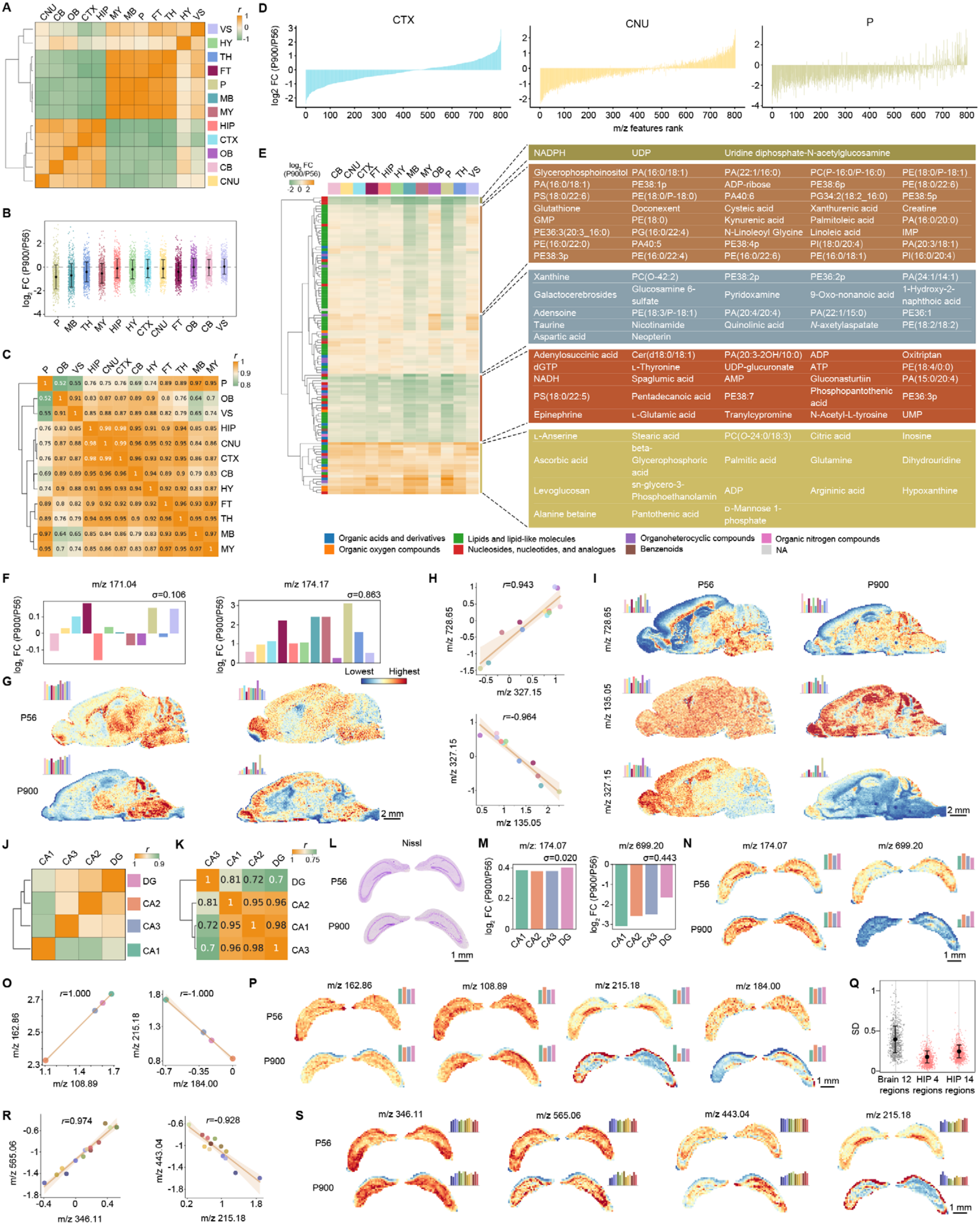
Characterization of metabolic alterations within the whole mouse brain during aging. (A) Heatmap matrix of pairwise Pearson correlations between anatomical regions in the brains of aged mice. Correlations were calculated using the intensities of 802 detected features across all pixels within each region. (B) Jitter plot of log_2_ FC in feature intensities across anatomical regions between aged mice (P751 and P900) and young adult (P56), shown on the *y* axis of this graph as “P900/P56”, with brain regions ordered by variance across all metabolites. Dots are color-coded by the 12 anatomical regions as in (**A**); black dots with error bars indicate mean ± SD. (C) Heatmap of pairwise Pearson correlations between changes in feature intensities across different brain regions, comparing aged (P751 and P900) and young adult (P56) mice. Correlations were calculated using log_2_ FC (aged vs. young adult mice) of average intensities for 802 detected features within each region. (D) Bar plots of log_2_ FC for the average metabolite intensities in the cerebral cortex (CTX), cerebral nuclei (CNU), and pons (P) between aged and young adult mice. The 802 detected features (*x* axis) are ranked from lowest to highest FC for levels in the cortex. The same ranking order is applied to the cerebral nuclei and pons for comparison. (E) Heatmap of log_2_ FC for 115 annotated metabolites in 12 anatomical brain regions between aged and young adult mice. Metabolites were categorized based on chemical classes using the HMDB classification scheme. Color represents the log_2_ FC value of the metabolite. (F) Bar plots showing log_2_ FC for m/z 171.04 (9-oxo-nonanoic acid) and m/z 174.17 (argininic acid) intensities across 12 anatomical regions between young adult (P56) and aged (P751 and P900) mice. σ, standard deviations. Bars are colored by anatomical regions as in (**A**). (G) MALDI images illustrating the spatial distributions of m/z 171.04 (left) and m/z 174.17 (right) in young adult (top) and aged (bottom) mouse brains at a resolution of 100 × 100 μm^2^ per pixel. Insets (top left of each image) show bar plots of average metabolite intensities across 12 brain regions, color-coded as in (**A**). (H) Correlation plots of log_2_ FCs in feature intensities between m/z 327.15 (docosahexaenoic acid) and m/z 728.65 (PE (18:0/P-18:1)) and between m/z 135.05 (hypoxanthine) and m/z 327.15 across 12 anatomical brain regions between aged and young adult mice. Pearson correlation coefficients (*r*) are 0.943 and –0.964, respectively. Dots are colored by anatomical regions as in (**A**). (I) MALDI images illustrating the spatial distributions of m/z 728.65, m/z 135.05, and m/z 327.15 in young adult and aged mouse brains at 100 × 100 μm^2^ pixel resolution. Insets (top left of each image) show bar plots of average metabolite intensities across 12 brain regions, color-coded as in (**A**). (J) Heatmap matrix of pairwise Pearson correlations among four hippocampal subregions in aged mice (P751 and P900). Correlations were calculated using the intensities of 802 detected features across all pixels within each subregion. (K) Heatmap matrix of pairwise Pearson correlations showing changes in feature intensities across four hippocampal regions between aged and young adult mice. Correlations were calculated using log_2_ FC (aged vs. young adult mice) of average intensities for 802 detected features within each subregion. (L) Nissl-stained images of hippocampal sections from young adult (P56) and aged (P900) mice. (M) Bar plots showing log_2_ FC in average intensities of m/z 174.07 (*N*-acetyl aspartate) (left) and m/z 699.20 (right) across four hippocampal subregions between aged and young adult mice. σ, standard deviations. Bars are color-coded by hippocampal subregions as in (**J**). (N) MALDI images illustrating the spatial distributions of m/z 174.07 and m/z 699.20 in young adult (P56) and aged (P900) mouse hippocampi at 100 × 100 μm^2^ resolution. Insets (top right of each image) show bar plots of average metabolite intensities across four hippocampal subregions, color-coded as in (**J**). (O) Correlation plots of log_2_ FC values between young adult and aged mice for m/z 108.89 vs. m/z 162.86 and m/z 184.00 vs. m/z 215.18 in four hippocampal subregions. *r*, Pearson correlation coefficients. Dots are color-coded by hippocampal subregions as in (**J**). (P) MALDI images illustrating the spatial distributions of m/z 162.86, m/z 108.89, m/z 215.18, and m/z 184.00 in young adult (P56) and aged (P900) mouse brains at 100 × 100 μm^2^ pixel resolution. Insets (top right of each image) show bar plots of average metabolite intensities across four hippocampal subregions, color-coded as in (**J**) (Q) Jitter plot showing the SDs of log_2_ FC between young adult and aged mice for the mean intensity of all 802 features across 12 anatomical brain regions, four hippocampal regions (CA1, CA2, CA3, and DG), and 14 hippocampal subregions (as defined in Figure 4H). Black dots represent the mean of the SD values for each group, and the vertical bars represent the SD within each group. (R) Correlation plots showing log_2_ FC in feature intensities between m/z 346.11 (AMP) and m/z 565.06 (uridine 5’-diphosphate galactose) and between m/z 215.18 and m/z 443.04 in 14 hippocampal subregions between young adult and aged mice. *r*, Pearson correlation coefficients. Dots are color-coded by hippocampal subregions as in Figure 4F. (S) MALDI images illustrating the spatial distributions of m/z 346.11, m/z 565.06, m/z 443.04, and m/z 215.18 in the brains of young adult (P56) and aged (P900) mice at 100 × 100 μm^2^ pixel resolution. Insets (top right of each image) show bar plots of average metabolite intensities across 14 hippocampal subregions, color-coded as in Figure 4F. The color scale represents correlation strength in (**A, C, E, J, and K**), higher correlations or log_2_FC are shown in orange, lower in green

Among the 115 annotated metabolites, distinct aging-associated metabolic subclusters were identified. A cluster of nucleosides, nucleotides, and their analogs (e.g., NADPH, UDP) showed a global decline across all brain regions during aging (i.e., relative to their abundances in the young adult mouse brain) (**Figure 6E**). Another cluster, mainly comprising lipids and lipid-like molecules (e.g., glycerophosphoinositol, PA (16:0/18:1)), was substantially downregulated in most brain regions. A third cluster (e.g., xanthine, galactocerebrosides) showed modest yet predominantly declining trends, whereas a fourth group (e.g., adenylosuccinic acid, 2’-deoxyguanosine 5’-triphosphate (dGTP)) remained largely unchanged overall but showed region-specific increases. Additionally, a subset of metabolites exhibited substantially increased abundances (e.g., L-anserine, stearic acid) across multiple brain regions (**Figure 6E**). Notably, the metabolic feature m/z 171.04 (9-oxo-nonanoic acid) showed highly synchronized changes across brain regions, whereas m/z 174.17 (argininic acid) demonstrated regionally heterogeneous alterations (**Figures 6F and 6G**). Similarly, m/z 327.15 (docosahexaenoic acid) and m/z 728.65 (PE (18:0/P-18:1)) exhibited strong positive correlations in their aging-associated shifts, decreasing in the pons and midbrain while increasing in the ventricular systems, olfactory bulb, and cerebellum (**Figures 6H and 6I**). This pattern suggests that their trajectories during aging are synchronized at the regional level. In contrast, m/z 135.05 (hypoxanthine) displayed a strong negative correlation with m/z 327.15, indicating complementary metabolic responses to aging (**Figures 6H and 6I**). Overall, these findings suggest potential interdependencies among specific metabolites during aging.

The brain can be divided into twelve major regions, and in aged mice, the abundance of the same metabolite shows considerable variability across these regions. However, the degree of variation is relatively small among the four hippocampal subregions (CA1–3 and DG). This observation is supported by the strong correlations of metabolite levels across these subregions in aged mice (r = 0.9–1.0, **Figure 6J**). Furthermore, analysis of metabolic alterations from adult to aged mice revealed that the four hippocampal subregions exhibit highly convergent metabolic changes with particularly high synchronization within CA1–3 (**Figure 6K**), By assessing the ratios of metabolite abundance between aged and young adult hippocampal subregions, we found that certain features, such as m/z 174.07 (*N*-acetylaspartate), exhibited highly synchronous changes across the subregions, whereas others, such as m/z 699.20, demonstrated greater regional variability (**Figures 6L–6N**). Correlation analysis of senescence-associated metabolic changes across hippocampal subregions identified metabolite pairs such as m/z 108.89 and m/z 162.86, which displayed near**-**perfect synchronization (r = 1.000, i.e., r = 0.999994), whereas other pairs, such as m/z 215.18 and m/z 184.00, exhibited an inverse correlation (r = –1.000), indicating complementary metabolic shifts (**Figures 6O and 6P**).

Our dataset also enables more detailed spatial metabolic analyses. Using the hippocampus as an example, for each of the 802 metabolite peaks we computed the senescence-associated change (log_2_ FC of aged vs. young adult values) within anatomical partitions and then calculated the standard deviation (SD) of these changes across partitions. We compared the distributions of these per-peak SDs under three anatomical partition schemes—(i) 12 major brain regions covering the whole brain, (ii) four hippocampal regions, and (iii) 14 fine-grained hippocampal subregions. The distribution of SDs was broadest under the 12-region scheme, indicating greater between-region variability across the whole brain, whereas variability was reduced within the hippocampal partitions, an effect that was particularly pronounced at the level of the four hippocampal regions (mean±SD: level of 12 brain regions, 0.372±0.171; level of 4 hippocampal subregions, 0.146±0.077; level of 14 hippocampal microregions, 0.217±0.083, **Figure 6Q**).

To assess how aging-associated metabolic variability manifests at different spatial scales, we calculated the SD of the FCs not only across the 12 major brain regions but also within their finer subdivisions (3–11 subregions each). This comparison shows whether age-related alterations are broadly consistent across large regions or display pronounced intra-regional heterogeneity (**Figure S21**). The cerebral cortex and thalamus had relatively narrow SD ranges, indicative of stable and coordinated metabolic responses during aging. In contrast, regions such as the fiber tracts and ventricular systems displayed markedly broader variability, reflecting heterogeneous and regionally divergent metabolic alterations. Consistent with developmental metabolic trends observed across the 12 main brain regions, m/z 346.11 (adenosine monophosphate, AMP) and m/z 565.06 (uridine 5’-diphosphate galactose) had highly synchronized aging-related changes across hippocampal subregions (*r* = 0.974), whereas m/z 215.18 displayed a strong inverse correlation with m/z 443.04 (*r* = –0.928) (**Figures 6R and 6S**). These findings collectively suggest that whereas varying degrees of metabolic coordination exist across different brain regions, some regions (e.g., cerebral cortex and thalamus) exhibit particularly high regional metabolic synchronization during aging, potentially reflecting shared physiological or pathological processes associated with senescence.

## Discussion

In this study, we have established a comprehensive spatiotemporal metabolic atlas of the neonatal, young adult, and aged mouse brain through integration of whole-brain MALDI-MSI datasets. By combining high spatial and temporal resolution with detailed brain region annotation, our study offers new perspectives and valuable data for understanding metabolic mechanisms in brain development and aging. Our dataset not only provides large-scale, whole-brain metabolomic data across the lifespan but also elucidates the fine-scale distribution and spatiotemporal variation patterns of metabolites across brain regions.

Emerging technologies such as MetaVision3D^21^ allow automated three-dimensional reconstruction of metabolic landscapes in adult wild-type animals and disease models via computational integration of serial two-dimensional sections. Building on these advances, our work achieves continuous developmental mapping from the neonatal stage to senescence, offering enhanced resolution in both spatial and temporal dimensions. Conventional metabolomics typically relies on analysis of one or a few two-dimensional slices, which can effectively capture metabolic distributions in local planes and provide detailed quantitative insights at the sampled locations but cannot reconstruct the continuous metabolic gradients in three-dimensional space or resolve inter-regional metabolic networks. By aligning metabolic data with the ABA^42^, we overcame the inherent limitations of conventional two-dimensional slice analysis. The resulting resource complements existing spatial transcriptomics^33,34^ and proteomics^67^ datasets, whereas integration with Nissl staining and multi-temporal registration provides a robust framework for multi-omics studies, facilitating comprehensive analyses of brain development, aging, and disease mechanisms.

Our findings highlight that brain metabolism shows both alignment with classical anatomical regions and functional heterogeneity within these structures. The selective enrichment of L-glutamate in regions such as the olfactory bulb outer plexiform layer and hippocampal pyramidal layer underscores the close link between metabolic composition and the distribution of excitatory neurons^33^, supporting the notion that neurotransmitter-specific metabolism shapes local circuit function. In contrast, the pronounced metabolic homogeneity observed in white matter fiber tracts, particularly in lipid-rich modules, suggests that coordinated metabolic activity may be critical for maintaining structural integrity and long-distance signaling, potentially mediated by inter-regional metabolic regulation rather than solely by local glial support^68,69^. Together, these patterns indicate that metabolism can both reflect and support region-specific functional demands.

Building on this, the metabolic divergence that we found among hippocampal subregions and between layers of the olfactory bulb indicates that spatial metabolomics can resolve fine-scale functional differences not readily apparent from classical anatomical segmentation. Furthermore, modules spanning multiple anatomical regions, such as those linking the brainstem, midbrain, and cortex, suggest the existence of long-range metabolic coupling, which may underlie the energetic and biosynthetic needs of widespread neurotransmitter systems and inter-regional communication^70^. A previous study based on principal component analysis of metabolomic profiles has shown that cerebral regions cluster closely together and are clearly separated from brainstem regions along the primary principal component, whereas the cerebellum forms a distinct cluster along the secondary component^17^. Such spatial separation of metabolic phenotypes mirrors the major anatomical divisions of the brain and has been similarly observed at the proteomic and transcriptomic levels^33,67^. Our observation of a strong positive metabolic correlation between the brainstem and cerebellum and of a negative correlation between the brainstem and cerebrum is consistent with this region-specific molecular organization, further supporting the notion that brain metabolic patterns are tightly linked to anatomical and functional specialization. In addition, our high-resolution data provide an interesting complement to previously reported differentiation–dedifferentiation trajectories of brain development^17^, suggesting that significant metabolic heterogeneity during development (e.g., formation of cortical stratification gradients) gives way to metabolic synchronization during aging (e.g., elevated correlation of hippocampal subregions).

Emerging evidence had established a close linkage between Alzheimer’s disease (AD) pathogenesis and dysregulated lipid homeostasis^71,72^, and studies have reported that knocking down gene expression of the group IV isoform of phospholipase A2 (GIVA-PLA 2) ameliorates multiple amyloid β–dependent dysfunctions in AD mice^73^. An analysis of serum and cerebrospinal fluid from patients and model mice has found that amyotrophic lateral sclerosis (ALS) presents with marked impairments in energy metabolism, including glucose and lipid metabolism^74^. For example, glycosphingolipid metabolism is significantly dysregulated in ALS patients and in the SOD1^G93A^ mouse model, and inhibition of glycosphingolipid synthesis accelerates the progression of the disease whereas exogenous GM3 infusion delays paralysis and improves survival, suggesting that targeting glycosphingolipid metabolism is a potential therapeutic strategy for ALS^75^. These studies suggest that metabolic abnormalities play an important role in neurodegenerative diseases and aging. Our atlas establishes a foundational reference framework for different mouse brains under homeostatic conditions, which can be used in the future to further explore the metabolic details of brain development and aging, to understand the changes in brain metabolism during aging, and also to serve as a comparison with models of neurodegenerative diseases for the purposes of identifying new preventative, diagnostic, and therapeutic strategies.

A substantial limitation of our metabolic atlas stems from the choice of MALDI matrix, which inherently affects the range and efficiency of metabolite detection. Matrix selection is primarily determined by the laser wavelength and the chemical nature of target analytes: highly polar metabolites are preferentially ionized in polar matrices, whereas nonpolar compounds favor nonpolar matrices. No single matrix can efficiently ionize all metabolite classes, resulting in selective detection. Common small-molecule matrices include 2,5-dihydroxybenzoic acid (DHB)^76^, α-cyano-4-hydroxycinnamic acid (CHCA)^77^, and 9-aminoacridine (9-AA)^78^, each optimized for specific compound classes. DHB is frequently applied for lipids and polysaccharides, CHCA for peptides and oligosaccharides, and 9-AA in negative-ion mode for organic acids and phospholipids. We used 1,5-diaminonaphthalene (1,5-DAN) because of its high ionization efficiency for phospholipids, glycolipids, and small metabolites including nucleotides. Nevertheless, the use of a single matrix entails inherent biases. To overcome this, future studies could apply multiple matrices tailored to the chemical nature of target analytes or even develop novel matrices, enabling broader and more balanced metabolomic coverage. Additionally, the current metabolite coverage remains incomplete, with numerous detected compounds awaiting structural annotation. Ongoing expansion initiatives aim to augment the database’s compound identification substantially through advanced MS-based annotation pipelines. Although regional metabolic mapping has been achieved at the anatomical level, the existing spatial resolution precludes precise differentiation of metabolic heterogeneity among neural cell subpopulations such as astrocytes and oligodendrocytes. We plan to combine higher-resolution MALDI-MSI with single-cell metabolomics to enable dynamic tracking of metabolites at the single-cell level. Turning to the temporal dimension of neurometabolic regulation, much remains underexplored. The static sampling methodology used here limits detection of transient metabolic fluctuations occurring on minute-to-hour timescales. Future iterations will incorporate *in vivo* microdialysis with intensified temporal sampling to capture real-time metabolic dynamics during brain state transitions. Finally, cross-species translational considerations must be acknowledged. Although core metabolic pathways are highly conserved, primate-specific features—particularly in lipid metabolism and neurotransmitter regulation^79^—may impact the clinical relevance of findings in murine models for neurodegenerative disease. At present, data on mouse brain metabolism remains limited, and the potential interrelationships of different metabolites in the studied regions still require additional experiments to validate. Ultimately, establishing multispecies metabolic reference frameworks (non-human primates, human organoids) will be essential for enhancing translational predictability.

## Author Contributions

W.-P.G. conceived and supervised the project. W.-P.G., J.L.L., Z.B., M.Y., F.J., and M. Hu designed experiments. D.Y., J.L.L., M.Y., Z.B., and M. He performed brain sample collection. D.Y. performed metabolomics measurements and analysis of the 10 large brain regions with LC-MS. F.J., M.Y., and J.L.L. performed brain tissue sectioning. F.J., Z.B., J.L.L., M.Y., and L.C.H. performed MALDI-MSI experiments. M.Y. and Z.B. performed Nissl staining, acquired microscopic images, and analyzed imaging data. Z.B., Z.Y., Q.Z., and M.L. performed the registration and visualization. Q.Z., M.L., and Z.Y. participated in brain region registration. Z.B., M.Y., and W.-P.G. assisted with registration and visualization. Z.F. assisted with mouse breeding and maintenance. Z.B. performed metabolomic data analysis. F.J., L.C.H., and M. Hu assisted with MALDI data extraction, alignment, and metabolite verification. W.-P.G. and J. Z. provided reagents for the project. Z.B. designed the website for data sharing. Z.B. and W.-P.G. wrote the manuscript with input from all authors. All authors discussed, reviewed, and edited the manuscript.

## Acknowledgements

We thank the members of the Ge laboratory for their advice and discussion. We gratefully acknowledge Wenlong Li, Shufang Huang, and Ruirui Shen at the animal core facility of CIBR for assistance with animal care and purchasing. We thank the HPC core facility of CIBR for data registration and visualization, Guidon Pharmaceutics Support for technical support with MALDI-MS, the MS Core at Changping Laboratory for assistance with MALDI-MSI and MALDI-MS/MS, and HE/Nissl staining imaging at the Imaging Center of CIBR. We also thank Zheng Chen for their critical feedback. This work received support from Youth Beijing Scholar Program, and funds from CIBR to W.-P.G.

## Data availability

The data generated and/or analyzed in the current study are available (https://metabolismocean.org/brainatlas), and also see **Figure S22**. Tutorials on how to use the online atlas are available at https://metabolismocean.org/overview.

## Supplementary Figure Legends

**Figure S1. Metabolically defined tissue module 1.** Uniform Manifold Approximation and Projection (UMAP) visualization (top left) and subcluster spatial maps of metabolic module 1. The red dots represent the location of metabolic module 1, and the gray dots represent the locations of all pixels in the P56 mouse brain.

**Figure S2. Metabolically defined tissue module 2.** UMAP visualization (top left) and subcluster spatial maps of metabolic module 2. The red dots represent the location of metabolic module 2, and the gray dots represent the locations of all pixels in the P56 mouse brain.

**Figure S3. Metabolically defined tissue module 3.** UMAP visualization (top left) and subcluster spatial maps of metabolic module 3. The red dots represent the location of metabolic module 3, and the gray dots represent the locations of all pixels in the P56 mouse brain.

**Figure S4. Metabolically defined tissue module 4.** UMAP visualization (top left) and subcluster spatial maps of metabolic module 4. The red dots represent the location of metabolic module 4, and the gray dots represent the locations of all pixels in the P56 mouse brain.

**Figure S5. Metabolically defined tissue module 5.** UMAP visualization (top left) and subcluster spatial maps of metabolic module 5. The red dots represent the location of metabolic module 5, and the gray dots represent the locations of all pixels in the P56 mouse brain.

**Figure S6. Metabolically defined tissue module 6.** UMAP visualization (top left) and subcluster spatial maps of metabolic module 6. The red dots represent the location of metabolic module 6, and the gray dots represent the locations of all pixels in the P56 mouse brain.

**Figure S7. Metabolically defined tissue module 7.** UMAP visualization (top left) and subcluster spatial maps of metabolic module 7. The red dots represent the location of metabolic module 7, and the gray dots represent the locations of all pixels in the P56 mouse brain.

**Figure S8. Metabolically defined tissue module 8.** UMAP visualization (top left) and subcluster spatial maps of metabolic module 8. The red dots represent the location of metabolic module 8, and the gray dots represent the locations of all pixels in the P56 mouse brain.

**Figure S9. Metabolically defined tissue module 9.** UMAP visualization (top left) and subcluster spatial maps of metabolic module 9. The red dots represent the location of metabolic module 9, and the gray dots represent the locations of all pixels in the P56 mouse brain.

**Figure S10. Metabolically defined tissue module 10.** UMAP visualization (top left) and subcluster spatial maps of metabolic module 10. The red dots represent the location of metabolic module 10, and the gray dots represent the locations of all pixels in the P56 mouse brain.

**Figure S11. Metabolically defined tissue module 11.** UMAP visualization (top left) and subcluster spatial maps of metabolic module 11. The red dots represent the location of metabolic module 11, and the gray dots represent the locations of all pixels in the P56 mouse brain.

**Figure S12. Metabolically defined tissue module 12.** UMAP visualization (top left) and subcluster spatial maps of metabolic module 12. The red dots represent the location of metabolic module 12, and the gray dots represent the locations of all pixels in the P56 mouse brain.

**Figure S13. Metabolically defined tissue module 13.** UMAP visualization (top left) and subcluster spatial maps of metabolic module 13. The red dots represent the location of metabolic module 13, and the gray dots represent the locations of all pixels in the P56 mouse brain.

**Figure S14. Metabolically defined tissue module 14.** UMAP visualization (top left) and subcluster spatial maps of metabolic module 14. The red dots represent the location of metabolic module 14, and the gray dots represent the locations of all pixels in the P56 mouse brain.

**Figure S15. Anatomical registration of the P56 mouse brain to the ABA and inter-region correlations.** (A) Spatial plots of P56 mouse brain slices, with anatomical regions color-coded. Each dot represents a pixel. (B) Heatmap matrix of pairwise Pearson correlations between anatomical regions in young adult (P56) mice. Correlations were calculated using the intensities of 802 detected features across all pixels within each region. The color scale represents correlation strength (r), with strong positive correlations in orange and strong negative correlations in green.

**Figure S16. Characterization of the spatial distribution of metabolic modules.** (A) Representative registrations are shown to compare corresponding metabolic modules with anatomical tissue regions on the same slice. The blue-black dots represent the locations of the metabolic modules, and the brain region color scheme is consistent with that in panel **Figure S15**. (B) Bar plots displaying the proportions of metabolic modules across anatomical regions in P56 mouse brains, shown for three individual mice and for their combined data. Each bar represents one anatomical region, with colors denoting distinct metabolic modules.

**Figure S17. Metabolic characterization of metabolic modules.** (A) Heatmap showing the correlations between the 115 annotated metabolites in the P56 mouse brain. Strong positive correlations are in red; strong negative correlations are in green. (B) Bar plot displaying the percentage of m/z > 500 species in each metabolic module. (C) Violin plots of Pearson correlations within the 802 peaks extracted from the P56 mouse brain across the different metabolic modules.

**Figure S18. Region-specific distribution of m/z 175.08 detected in the young adult mouse brain by untargeted metabolomics.** Bar plots of the abundance of the metabolic feature m/z 175.08 across 10 anatomically defined brain regions in mice, as measured by untargeted LC-MS metabolomics using C18-negative ionization mode. Each bar represents the mean ± standard error of the mean (SEM) from three biological replicates. 10 regions including the cerebellum (CB), cerebral nuclei (CNU), cerebral cortex (CTX), hippocampus (HIP), hypothalamus (HY), midbrain (MB), medulla (MY), olfactory bulb (OB), pons (P) and thalamus (TH).

**Figure S19. P4 mouse brain manual anatomy registration.** Spatial plots of P4 mouse brain slices. Colors indicate different brain regions. Each dot represents a pixel. Color scheme is the same as in Figure S15.

**Figure S20. Registration of aged mouse brain anatomy to the ABA.** Spatial plots of P751 and P900 mouse brain slices colored by anatomical labels. Each dot represents a pixel. Color scheme is the same as in Figure S15.

**Figure S21. Jitter plot of region-specific variability in aging-related metabolic changes across brain subregions.** Jitter plot showing the standard deviation (SD) of the fold change (FC; aged/young adult) for individual metabolic features across subregions of major brain areas. Each point represents one of the 802 features, and its value reflects the heterogeneity of its age-related change across subregions. FC values were calculated from the global mean intensity of each group, obtained by aggregating all data points from the three biological replicates (n = 3 mice per group) for a given brain region. Regions include: 3 subregions in the cerebellum (CB; cerebellar nuclei, cerebellar cortex, and others), 8 in the cerebral nuclei (CNU; lateral septal complex, caudal pallidum, dorsal pallidum, medial pallidum, ventral pallidum, dorsal striatum, ventral striatum, and striatum-like amygdalar nuclei), 3 in the cerebral cortex (CTX; cortical subplate, hippocampal formation, and isocortex), 3 in the fiber tracts (FT; anterior commissure–olfactory limb, lateral olfactory tract–body, and others), 4 in the hippocampus (Ammon’s horn, dentate gyrus, fasciola cinerea, and indusium griseum), 5 in the hypothalamus (HY; lateral zone, medial zone, periventricular region, periventricular zone, and others), 4 in the midbrain (MB; motor-related, behavioral state–related, sensory-related, and others), 4 in the medulla (MY; motor-related, behavioral state–related, sensory-related, and others), 11 in the olfactory bulb (OB; accessory olfactory bulb, anterior olfactory nucleus, cortical amygdalar area, dorsal peduncular area, main olfactory bulb, nucleus of the lateral olfactory tract, olfactory areas, piriform-amygdalar area, piriform area, postpiriform transition area, and taenia tecta), 4 in the pons (P; motor-related, behavioral state–related, sensory-related, and others), 4 in the thalamus (TH; polymodal association cortex-related, sensory-motor cortex–related, and others), and 5 in the ventricular systems (VS; cerebral aqueduct, third ventricle, fourth ventricle, lateral ventricle, and central canal). Each point represents the SD of the FC for a single metabolic feature within a given subregion. Black dots indicate the mean SD for each group, and the vertical bars represent the SD of the SD values within each group.

**Figure S22. Screenshots of interactive website usage** We have developed a website that displays the spatial distribution of metabolites across the entire brain at different stages (P4, P56, and P751/900). Each slice can be zoomed in or out, and users can view both coronal and sagittal sections. For more details, please visit: https://metabolismocean.org/brainatlas.

## Methods

### Mice

C57BL/6 mice were obtained from Charles River Laboratory. For whole-brain MALDI imaging, the following mice were used: three neonatal mice at postnatal day 4 (P4), three young adult mice at P56, and three aged mice at P751 (n=1) or P900 (n=2). Mice were housed in groups of 1–5 animals/cage under a 12-hour light/dark cycle with ad libitum access to food and water and were maintained at a temperature of 18–23°C. All animal procedures were conducted in accordance with the guidelines of the Institutional Animal Care and Use Committee (IACUC) at the Chinese Institute for Brain Research, Beijing.

### Tissue preparation for MALDI imaging

Coronal and sagittal brain slices were obtained from nine male C57BL/6 mice. The animals were euthanized in a different manner at each stage: P4 (n = 3) using ice, P56 (n = 3) with isoflurane, and P751/900 (n = 3) with isoflurane before decapitation. After euthanasia, the heads were immersed in 0–4°C saline for ∼10 seconds, after which the brains were carefully removed on ice. The intact brains were then placed in a foil “boat”, floated on liquid nitrogen, and flash-frozen for ∼30 seconds before storage at –80°C. Brain slices were prepared at –20°C using a Leica 3050S cryostat-microtome, sectioned at 12-μm thickness, and mounted onto pre-cooled ITO-coated glass slides (Wuhan Jingge Solar Energy Technology Co., Ltd.) for MALDI matrix application.

### MALDI-MSI

Brain tissue sections were air-dried under a vacuum for 20 minutes. Each ITO-coated glass slide was marked with a Teach Marker and then scanned at a resolution of 7200 dpi. An electric field-assisted circulation matrix sprayer (HTX M3+ Sprayer, HTX Imaging) was used to apply an even layer of matrix. The matrix solution consisted of 4.39 mg/mL 1,5-DAN hydrochloride in a 50% ethanol aqueous solution with 55 mM HCl, and the total spray volume was 250 μL. MSI was performed using the rapifleX MALDI-TOF/TOF system (Bruker Daltonics) equipped with a 10-kHz smartbeam 3D laser. The acquisition parameters were set to negative ion mode, with a laser power of 50% (offset: 10%), a lens voltage of 11.35 kV, and a reflector voltage of 20.85 kV. The mass-to-charge ratio (m/z) range was 100–1200 Da, and imaging spatial resolution was set to either 100 μm or 20 μm. Each spectrum consisted of 100 laser shots. Raw spectral data were imported into SCiLS Lab 2023c (Bruker Daltonik GmbH) for further analysis, with normalization to total ion chromatogram (TIC).

### MALDI MS/MS

MS/MS fragmentations were performed on the rapifleX MALDI-TOF/TOF system in LIFT mode for further structural confirmation of the identified metabolites. Detailed information on fragmentation patterns and analysis methods is provided in the Supporting Information. Metabolites were identified or predicted by comparing MS or MS/MS spectra with those of standard compounds or by referencing established databases, including MassBank (http://www.massbank.jp/), the Human Metabolome Database (http://www.hmdb.ca/), and LIPID MAPS (http://www.lipidmaps.org/).

### ABA registration

During data acquisition, we simultaneously collected Nissl staining data to facilitate registration to the ABA^42^. To map our MALDI data to the ABA, we used a two-step registration process, first aligning our MALDI images to our Nissl-stained images and then registering our Nissl images to the Nissl-stained reference from ABA, resulting in the final alignment of MALDI data to ABA. For the first step, as MALDI data are relatively sparse, we first visualized these data as images using OpenCV, mapping intensity values to their corresponding coordinates. Given that the transformations between MALDI and Nissl images involve only translation, scaling, rotation, and affine transformations without local deformations, we performed the alignment manually and efficiently using BigWarp (https://imagej.net/plugins/bigwarp). For the second step, we registered the Nissl images to the ABA. Both datasets were Nissl stained, making the registration process more straightforward. We first downsampled the data to ∼10 µm × 10 µm × 10 µm, manually removed the background, and then applied ANTs (https://stnava.github.io/ANTs/) for registration. As our data did not perfectly correspond to images in the ABA and some slices exhibited significant tilt angles, we selected different ABA slices to align the left and right hemispheres as needed. Because the left hemisphere of the ABA does not contain annotation information, we mirrored the ABA data before registration to ensure that annotation data were also available for the left hemisphere. In cases where severe deformations hindered ANTs registration, we performed manual adjustments using BigWarp. The resulting ABA annotation file is in .SVG format, from which we extracted structure IDs corresponding to specific points. Using the Allen SDK (https://allensdk.readthedocs.io/en/latest/), we retrieved brain region information associated with these structure IDs. And brain region definitions and nomenclature in this study were based on the ABA’s hierarchical classification system.

### MALDI-MSI data pre-processing and metabolic module analysis

MALDI-MSI data from the P56 mouse brain were further processed for UMAP analysis using Scanpy (v1.9.6)^80^. For UMAP analysis, the TIC-normalized intensities were transformed into a matrix, and batch correction across different slices was performed using Harmony. The integrated dataset was then used for cluster analysis and embedding of sagittal and coronal slices. Louvain clustering was applied to the first 50 principal components with parameters set to n_neighbors = 50 and resolution = 0.9, and the remaining settings were kept at their default values; this identified 16 clusters. Based on our prior knowledge and the spatial distribution of dots on the UMAP and pixel cluster maps, some clusters were merged. The functions scanpy.tl.pca, scanpy.external.pp.harmony_integrate, scanpy.pp.neighbors, scanpy.tl.umap, and scanpy.tl.louvain were used for processing. To identify ranked marker peaks in metabolic modules and anatomical regions, the Wilcoxon test with corrected ties was applied. Additionally, pairwise correlations of selected peaks were analyzed and visualized using the corr() function implemented in the pandas package (https://pandas.pydata.org/).

### Metabolic heterogeneity analysis of the hippocampus

The hippocampus from the P56 mouse brain coronal slices was further analyzed using UMAP based on MALDI-MSI data. After batch correction, Louvain clustering was applied to the first 50 principal components with parameters set to n_neighbors = 50 and resolution = 0.4, and the remaining settings were kept at their default values; this identified 7 clusters.

### Manual segmentation of P4 mouse brain regions

Spatial metabolomic data from P4 mouse brain tissue were processed into an AnnData object using Squidpy (v 1.3.1)^81^. Corresponding Nissl-stained histological images were obtained, and the spatial metabolomic data were co-registered with the Nissl images to ensure accurate spatial alignment. This alignment was verified by overlaying the metabolomic coordinates onto the Nissl image using Python-based visualization tools.

Manual delineation of brain regions was carried out using the Napari visualization tool^82^. The Nissl-stained image was loaded into Napari, and spatial metabolomic coordinates were superimposed as a point layer. The “Shapes” tool in Napari was then used to manually segment regions of interest in the brain, allowing for precise identification of anatomical structures based on the histological image. The segmented regions were saved as shape files for later analysis. These shape files were reloaded into the analysis pipeline to extract metabolomic data corresponding to the manually segmented brain regions. Average peak intensities for each brain region were calculated to analyze their correlations and developmental changes.

### Metabolic alterations during development and aging

To enable quantitative comparisons across developmental stages, all datasets were independently normalized using TIC normalization. Specifically, the raw intensities of each detected feature were divided by the total signal intensity of the corresponding sample batch (P4, P56, or P751/P900), yielding relative abundances.

For comparisons across age groups, MALDI-MSI data from P4, P56, and P751/P900 mouse brains were first normalized within each age group. A subset of 802 feature peaks deemed biologically relevant was extracted, and for each slice, the sum of intensities across these peaks was calculated for every pixel. The median of these total intensities across all pixels within each age group was then computed to derive FC factors between ages. Using these factors, P4 and P751/P900 datasets were scaled to match the P56 reference, generating an age-normalized dataset suitable for cross-age comparisons. Normalized values were then averaged across biological replicates within each anatomical region. Age-related changes were assessed by calculating the FC (P56/P4) of mean metabolite abundance within each brain region. Only metabolites detected in all samples across both developmental stages were included in the final comparison.

### Brain tissue metabolite extraction for LC-MS/MS

Brain tissues from different regions were retrieved from a −80 °C freezer and thawed on ice. Each sample was transferred to a homogenization tube, and 80% (vol/vol) acetonitrile/water solution was added in proportion to tissue weight to obtain extracts of equal concentration across brain regions. The homogenates were shaken at 4 °C for 30 min to ensure exhaustive extraction of metabolites into the solvent. After extraction, the samples were centrifuged at 21,130 g for 15 min at 4 °C (5424R, Eppendorf, Germany). The resulting supernatants were dried at room temperature using a vacuum concentrator (SPD2030P1-230, Thermo Fisher Scientific, USA) to obtain metabolite pellets. Residual supernatants from all samples were pooled, vortex-mixed, and centrifuged again (21,130g, 15 min, 4 °C) to remove particulates. The dried extract from this pooled sample was used as a quality-control (QC) sample. For untargeted metabolomic analysis, the dried metabolites were re-dissolved in 80% (vol/vol) acetonitrile, and the resulting supernatants were collected for LC–MS analysis.

### Metabolomic analysis by LC-MS/MS

Metabolite profiling was carried out on a high-resolution Quadrupole–Orbitrap mass spectrometer (Q Exactive; Thermo Fisher Scientific, USA) coupled to a Vanquish UHPLC system (Thermo Fisher Scientific) equipped with an ACQUITY UPLC BEH C18 column (2.1 × 100 mm, 1.7 μm; Waters). Both positive and negative electrospray ionization modes were employed. For chromatographic separation, the mobile phases were as follows: for positive mode, solvent A was water containing 0.1% (vol/vol) formic acid and solvent B was acetonitrile with 0.1% (vol/vol) formic acid; for negative mode, solvent A contained 5 mM ammonium acetate adjusted to pH 7.0 with ammonia, and solvent B was 100% acetonitrile. A linear gradient was applied as follows: 0–5 min, 5–30% B; 5–10 min, 30–95% B; 10–13 min, 95% B; 13–13.1 min, 95–5% B; 13–16 min, re-equilibration at 5% B. The flow rate was 0.3 ml min⁻¹, the column temperature 40 °C, and the autosampler 7 °C; the injection volume was 3 μl.

The ion source settings were: spray voltage, 3.0 kV; sheath gas, 30 a.u.; auxiliary gas, 10 a.u.; sweep gas, 5 a.u.; capillary temperature, 320 °C; S-lens RF level, 50; and auxiliary gas heater temperature, 350 °C. Full-scan MS data were acquired at a resolution of 70,000 with an AGC target of 3 × 10⁶, maximum injection time 200 ms, and m/z range 80–1,200. Data-dependent MS/MS (ddMS²) spectra were obtained twice from pooled samples, covering m/z ranges 80–600 and 500–1,200. ddMS² settings were: resolution 17,500; AGC target 5 × 10⁴; maximum injection time 80 ms; loop count 10; TopN 10; isolation window 1.6 m/z; stepped NCE 20, 30 and 40; minimum AGC target 1.0 × 10³; intensity threshold 1.3 × 10⁴; isotope exclusion on; and dynamic exclusion 6 s. Data acquisition and control were performed using Xcalibur software (Thermo Fisher Scientific). The LC–MS/MS raw data files were imported into Compound Discoverer 3.2 (Thermo Fisher Scientific) for peak detection, alignment, and compound annotation.

### Data visualization

All plots were generated in Python (v 3.11.5) using the packages matplotlib (v 3.7.3) and seaborn (v 0.12.2). Single-pixel analysis and visualizations were carried out using the Scanpy^80^ (v 1.9.6) and Squidpy^81^ (v 1.3.1) modules.

## References

1. A, G., et al. The natural axis of transmitter receptor distribution in the human cerebral cortex. Proceedings of the National Academy of Sciences of the United States of America 118, (2021).

2. Zilles, K., Palomero-Gallagher, N. & Schleicher, A. Transmitter receptors and functional anatomy of the cerebral cortex. Journal of Anatomy 205, 417 (2004).

3. Roh, E. & Kim, M.-S. Brain Regulation of Energy Metabolism. Endocrinol Metab (Seoul) 31, 519–524 (2016).

4. Kalia, L. V. & Lang, A. E. Parkinson’s disease. The Lancet 386, 896–912 (2015).

5. V B., et al. Differential expression of tyrosine hydroxylase and membrane dopamine transporter genes in subpopulations of dopaminergic neurons of the rat mesencephalon. Brain research. Molecular brain research 22, (1994).

6. A, B. & Sb, D. Dopamine neuron systems in the brain: an update. Trends in neurosciences 30, (2007).

7. Haber, S. N. & Knutson, B. The Reward Circuit: Linking Primate Anatomy and Human Imaging. Neuropsychopharmacol 35, 4–26 (2010).

8. Lammel, S. et al. Unique Properties of Mesoprefrontal Neurons within a Dual Mesocorticolimbic Dopamine System. Neuron 57, 760–773 (2008).

9. Damier, P., Hirsch, E. C., Agid, Y. & Graybiel, A. M. The substantia nigra of the human brain: II. Patterns of loss of dopamine-containing neurons in Parkinson’s disease. Brain 122, 1437–1448 (1999).

10. Cg, P., A, S. & W, D. Memantine: a NMDA receptor antagonist that improves memory by restoration of homeostasis in the glutamatergic system--too little activation is bad, too much is even worse. Neuropharmacology 53, (2007).

11. Ge, H. & H, B. The Yin and Yang of NMDA receptor signalling. Trends in neurosciences 26, (2003).

12. Tw, L., S, Z. & Yt, W. Excitotoxicity and stroke: identifying novel targets for neuroprotection. Progress in neurobiology 115, (2014).

13. Mj, D. & Dd, S. Extracellular hippocampal glutamate and spontaneous seizure in the conscious human brain. *Lancet (London*, England) 341, (1993).

14. J, L. & P, M. Chronic Glutamate Toxicity in Neurodegenerative Diseases-What is the Evidence? Frontiers in neuroscience 9, (2015).

15. Weltha, L., Reemmer, J. & Boison, D. The role of adenosine in epilepsy. Brain research bulletin 151, 46 (2018).

16. Masino, S. A., Masahito Kawamura, J. & Ruskin, D. N. Adenosine Receptors and Epilepsy: Current Evidence and Future Potential. International review of neurobiology 119, 233 (2014).

17. Ding, J. et al. A metabolome atlas of the aging mouse brain. Nat Commun 12, 6021 (2021).

18. Ivanisevic, J. et al. Brain Region Mapping Using Global Metabolomics. Chemistry & Biology 21, 1575–1584 (2014).

19. Shao, Y. et al. A metabolome atlas of mouse brain on the global metabolic signature dynamics following short-term fasting. Sig Transduct Target Ther 8, 1–12 (2023).

20. Tan, D. et al. A class of anti-inflammatory lipids decrease with aging in the central nervous system. Nat Chem Biol 19, 187–197 (2023).

21. Ma, X. et al. AI-driven framework to map the brain metabolome in three dimensions. Nat Metab 1–12 (2025)

22. Phulara, N. R., Rege, A., Bieberich, C. J. & Seneviratne, H. K. Mass Spectrometry Imaging Reveals Region-Specific Lipid Alterations in the Mouse Brain in Response to Efavirenz Treatment. ACS Pharmacol. Transl. Sci. 7, 2379–2390 (2024).

23. Vandereyken, K., Sifrim, A., Thienpont, B. & Voet, T. Methods and applications for single-cell and spatial multi-omics. Nat Rev Genet 24, 494–515 (2023).

24. Lm, O., Ba, O., Sb, L., J, Z. & Ch, L. Integrative multi-omics and systems bioinformatics in translational neuroscience: A data mining perspective. Journal of pharmaceutical analysis 13, (2023).

25. Zhu, K. et al. Multi-omic profiling of the developing human cerebral cortex at the single-cell level. Science Advances 9, eadg3754 (2023).

26. Jd, B., B, W., Hy, C. & Wj, G. ATAC-seq: A Method for Assaying Chromatin Accessibility Genome-Wide. Current protocols in molecular biology 109, (2015).

27. Lee, D.-S. et al. Simultaneous profiling of 3D genome structure and DNA methylation in single human cells. Nat Methods 16, 999–1006 (2019).

28. Chen, K. H., Boettiger, A. N., Moffitt, J. R., Wang, S. & Zhuang, X. Spatially resolved, highly multiplexed RNA profiling in single cells. Science 348, aaa6090 (2015).

29. Wang, X. et al. Three-dimensional intact-tissue sequencing of single-cell transcriptional states. Science 361, eaat5691 (2018).

30. Chang, T. et al. High-plex spatial RNA imaging in one round with conventional microscopes using color-intensity barcodes. Nat Biotechnol 1–13 (2025)

31. Zhang, M. et al. Molecularly defined and spatially resolved cell atlas of the whole mouse brain. Nature 624, 343–354 (2023).

32. Langlieb, J. et al. The molecular cytoarchitecture of the adult mouse brain. Nature 624, 333–342 (2023).

33. Yao, Z. et al. A high-resolution transcriptomic and spatial atlas of cell types in the whole mouse brain. Nature 624, 317–332 (2023).

34. Shi, H. et al. Spatial atlas of the mouse central nervous system at molecular resolution. Nature 622, 552–561 (2023).

35. Liu, H. et al. Single-cell DNA methylome and 3D multi-omic atlas of the adult mouse brain. Nature 624, 366–377 (2023).

36. Zu, S. et al. Single-cell analysis of chromatin accessibility in the adult mouse brain. Nature 624, 378–389 (2023).

37. Li, L. et al. Spatially resolved proteomics via tissue expansion. Nat Commun 13, 1–13 (2022).

38. He, J. et al. A Sensitive and Wide Coverage Ambient Mass Spectrometry Imaging Method for Functional Metabolites Based Molecular Histology. Advanced Science 5, 1800250 (2018).

39. Alexandrov, T. Spatial Metabolomics and Imaging Mass Spectrometry in the Age of Artificial Intelligence. Annual review of biomedical data science 3, 61 (2020).

40. Dj, H. Matrix-assisted laser desorption/ionization mass spectrometry of carbohydrates. Mass spectrometry reviews 18, (1999).

41. Caprioli, R. M., Farmer, T. B. & Gile, J. Molecular Imaging of Biological Samples: Localization of Peptides and Proteins Using MALDI-TOF MS. Anal. Chem. 69, 4751–4760 (1997).

42. Lein, E. S. et al. Genome-wide atlas of gene expression in the adult mouse brain. Nature 445, 168–176 (2007).

43. McInnes, L., Healy, J. & Melville, J. UMAP: Uniform Manifold Approximation and Projection for Dimension Reduction. https://arxiv.org/abs/1802.03426v3 (2018).

44. Wang, Q. et al. The Allen Mouse Brain Common Coordinate Framework: A 3D Reference Atlas. Cell 181, 936–953.e20 (2020).

45. Moffitt, J. R. et al. Molecular, spatial, and functional single-cell profiling of the hypothalamic preoptic region. Science 362, eaau5324 (2018).

46. Tasic, B. et al. Adult mouse cortical cell taxonomy revealed by single cell transcriptomics. Nat Neurosci 19, 335–346 (2016).

47. Z, Y., et al. A taxonomy of transcriptomic cell types across the isocortex and hippocampal formation. Cell 184, (2021).

48. Zeisel, A. et al. Cell types in the mouse cortex and hippocampus revealed by single-cell RNA-seq. Science 347, 1138–1142 (2015).

49. Heesch, C. M. Reflexes that control cardiovascular function. Advances in Physiology Education 277, S234 (1999).

50. Simons, M. & Nave, K.-A. Oligodendrocytes: Myelination and Axonal Support. Cold Spring Harb Perspect Biol 8, a020479 (2016).

51. Horai, H. et al. MassBank: a public repository for sharing mass spectral data for life sciences. J Mass Spectrom 45, 703–714 (2010).

52. Wishart, D. S. et al. HMDB: the Human Metabolome Database. Nucleic Acids Research 35, D521 (2007).

53. M, S., et al. LMSD: LIPID MAPS structure database. Nucleic acids research 35, (2007).

54. Nc, D. Glutamate uptake. Progress in neurobiology 65, (2001).

55. Ra, N. & Rc, M. Expression mechanisms underlying NMDA receptor-dependent long-term potentiation. Annals of the New York Academy of Sciences 868, (1999).

56. Ws, J., Sk, F., Wj, F., Cj, M. & G, W. Regulatory role for the arginine-nitric oxide pathway in metabolism of energy substrates. The Journal of nutritional biochemistry 17, (2006).

57. Jh, N., T, B. & B, W. N-Acetylaspartylglutamate: the most abundant peptide neurotransmitter in the mammalian central nervous system. Journal of neurochemistry 75, (2000).

58. W, Y. NAD+/NADH and NADP+/NADPH in cellular functions and cell death: regulation and biological consequences. Antioxidants & redox signaling 10, (2008).

59. A, G. Cyclic ADP-ribose: a new way to control calcium. Science (New York, N.Y.) 259, (1993).

60. La Cruz, V. P.-D., Carrillo-Mora, P. & Santamaría, A. Quinolinic Acid, an Endogenous Molecule Combining Excitotoxicity, Oxidative Stress and Other Toxic Mechanisms. Int J Tryptophan Res 5, IJTR.S8158 (2012).

61. van Meer, G., Voelker, D. R. & Feigenson, G. W. Membrane lipids: where they are and how they behave. Nat Rev Mol Cell Biol 9, 112–124 (2008).

62. Simons, K. & Ikonen, E. Functional rafts in cell membranes. Nature 387, 569–572 (1997).

63. Js, O. & El, S. Lipid composition of the normal human brain: gray matter, white matter, and myelin. Journal of lipid research 6, (1965).

64. Harrison, F. E., Green, R. J., Dawes, S. M. & May, J. M. Vitamin C distribution and retention in the mouse brain. Brain research 1348, 181 (2010).

65. Morland, C. & Nordengen, K. N-Acetyl-Aspartyl-Glutamate in Brain Health and Disease. Int J Mol Sci 23, 1268 (2022).

66. Innocenti, G. M. & Price, D. J. Exuberance in the development of cortical networks. Nat Rev Neurosci 6, 955–965 (2005).

67. Hu, B. et al. High-resolution spatially resolved proteomics of complex tissues based on microfluidics and transfer learning. Cell 188, 734–748.e22 (2025).

68. Funfschilling, U. et al. Glycolytic oligodendrocytes maintain myelin and long-term axonal integrity. Nature 485, 517–521 (2012).

69. Tcw, J. et al. Cholesterol and matrisome pathways dysregulated in astrocytes and microglia. Cell 185, 2213–2233.e25 (2022).

70. van den Brink, R. L., Pfeffer, T. & Donner, T. H. Brainstem Modulation of Large-Scale Intrinsic Cortical Activity Correlations. Front Hum Neurosci 13, 340 (2019).

71. Kao, Y.-C., Ho, P.-C., Tu, Y.-K., Jou, I.-M. & Tsai, K.-J. Lipids and Alzheimer’s Disease. International Journal of Molecular Sciences 21, 1505 (2020).

72. Chew, H., Solomon, V. A. & Fonteh, A. N. Involvement of Lipids in Alzheimer’s Disease Pathology and Potential Therapies. Front Physiol 11, 598 (2020).

73. Sanchez-Mejia, R. O. et al. Phospholipase A2 reduction ameliorates cognitive deficits in a mouse model of Alzheimer’s disease. Nat Neurosci 11, 1311–1318 (2008).

74. Jia, R. et al. Characteristics of serum metabolites in sporadic amyotrophic lateral sclerosis patients based on gas chromatography-mass spectrometry. Sci Rep 11, 20786 (2021).

75. Jc, D. et al. Glycosphingolipids are modulators of disease pathogenesis in amyotrophic lateral sclerosis. Proceedings of the National Academy of Sciences of the United States of America 112, (2015).

76. Wallace, W. E., Arnould, M. A. & Knochenmuss, R. 2,5-Dihydroxybenzoic acid: laser desorption/ionisation as a function of elevated temperature. International Journal of Mass Spectrometry 242, 13–22 (2005).

77. Beavis, R. C., Chaudhary, T. & Chait, B. T. α-Cyano-4-hydroxycinnamic acid as a matrix for matrixassisted laser desorption mass spectromtry. Organic Mass Spectrometry 27, 156–158 (1992).

78. Sr, F., S, N., A, I. & R, Z. Matrix-assisted laser desorption/ionization matrices for negative mode metabolomics. European journal of mass spectrometry (Chichester, England) 19, (2013).

79. Fonseca-Azevedo, K. & Herculano-Houzel, S. Metabolic constraint imposes tradeoff between body size and number of brain neurons in human evolution. Proceedings of the National Academy of Sciences 109, 18571–18576 (2012).

80. Wolf, F. A., Angerer, P. & Theis, F. J. SCANPY: large-scale single-cell gene expression data analysis. Genome Biol 19, 15 (2018).

81. Palla, G. et al. Squidpy: a scalable framework for spatial omics analysis. Nat Methods 19, 171– 178 (2022).

82. A, S., et al. Visual cohort comparison for spatial single-cell omics-data. IEEE transactions on visualization and computer graphics 27, (2021).

