## supplementary figures for "A high-resolution metabolic atlas of developing and aging mouse brains"

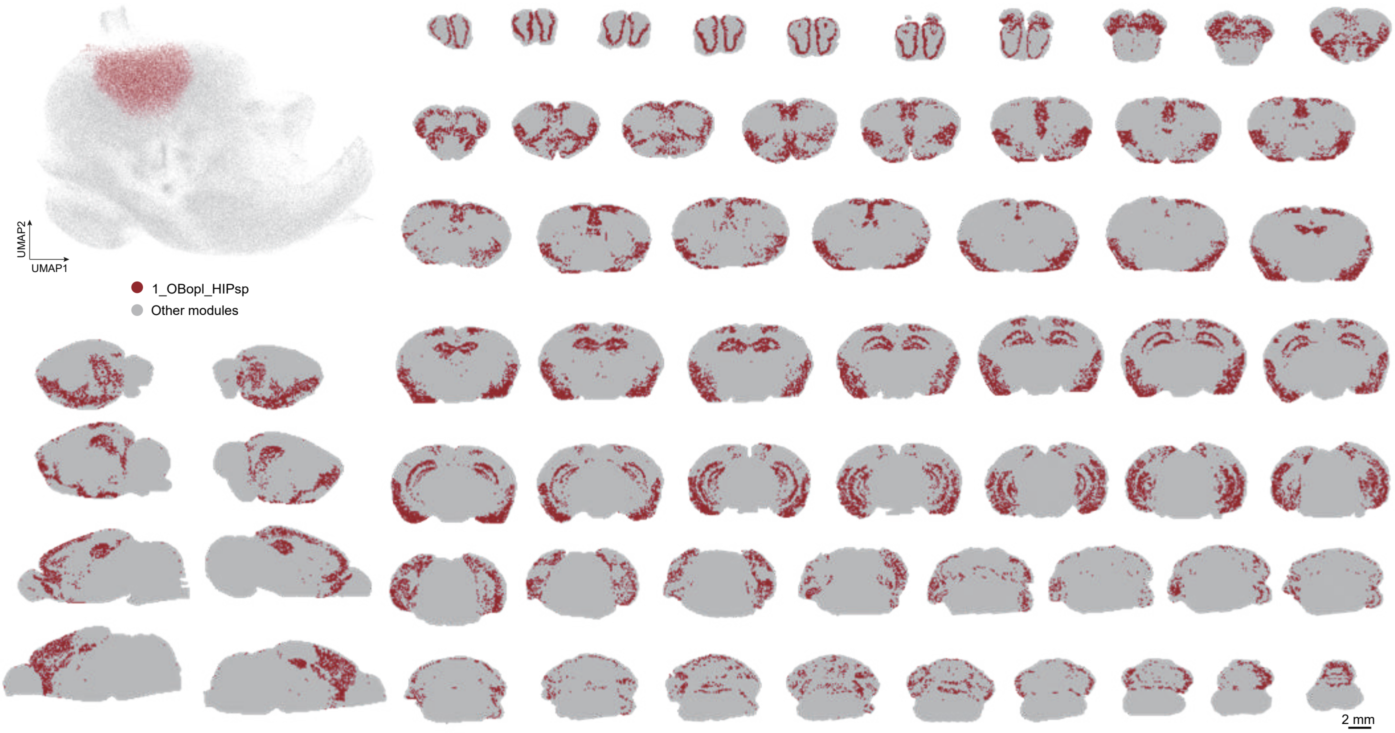


Bi *et al.* Figure S1.

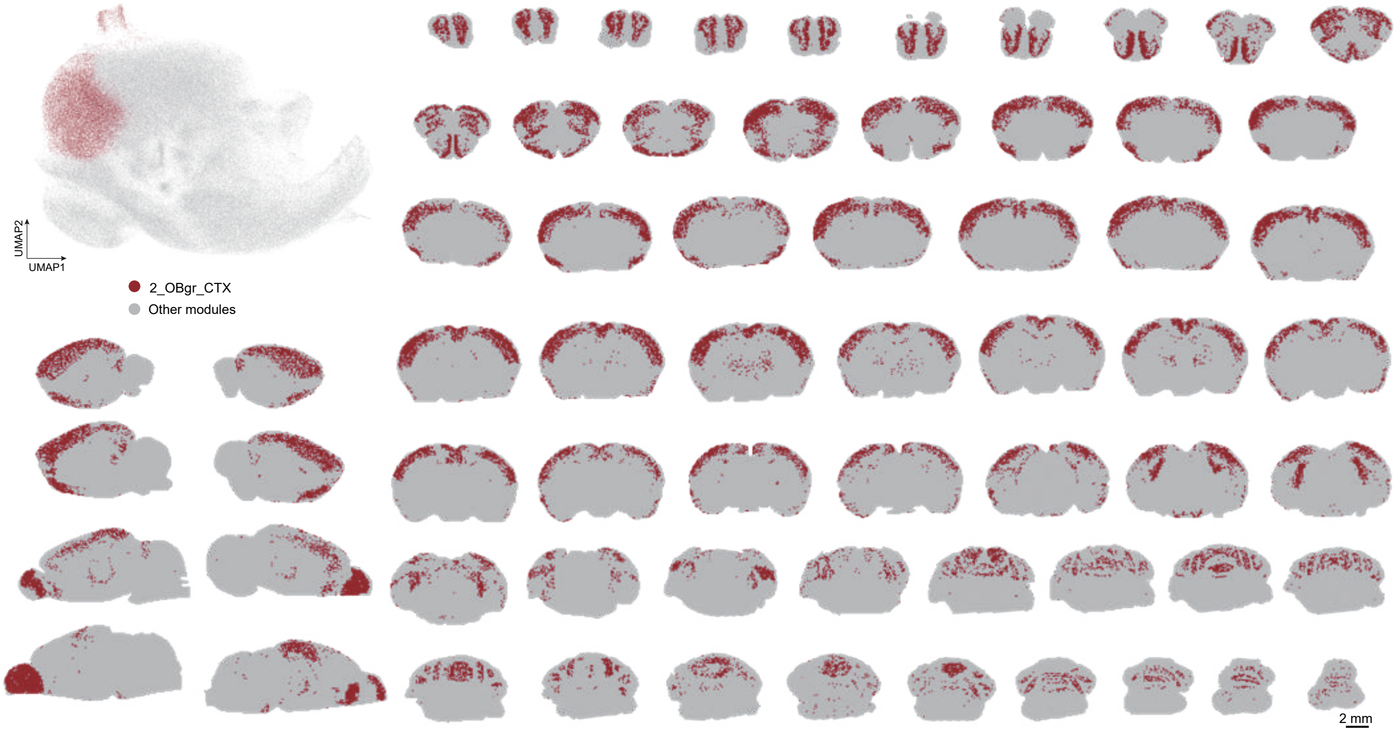


Bi *et al.* Figure S2.

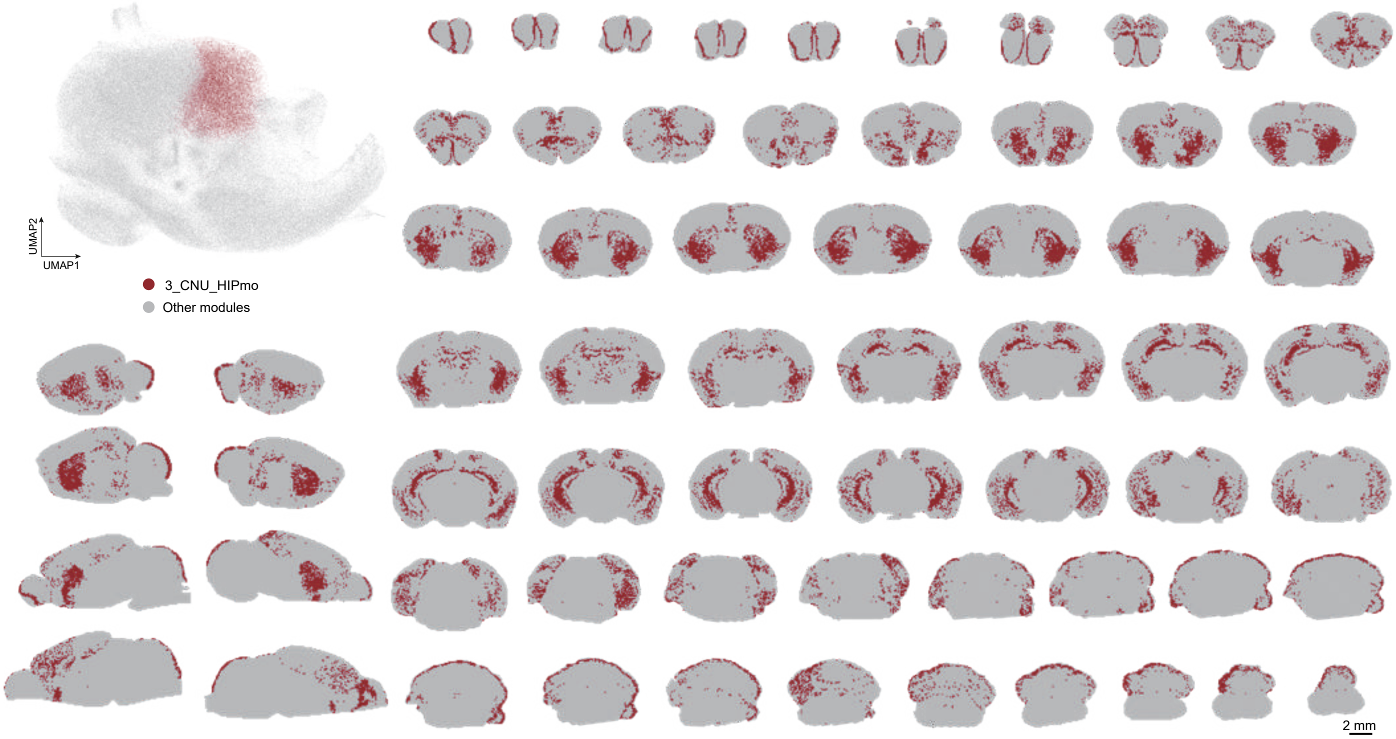


Bi *et al.* Figure S3.

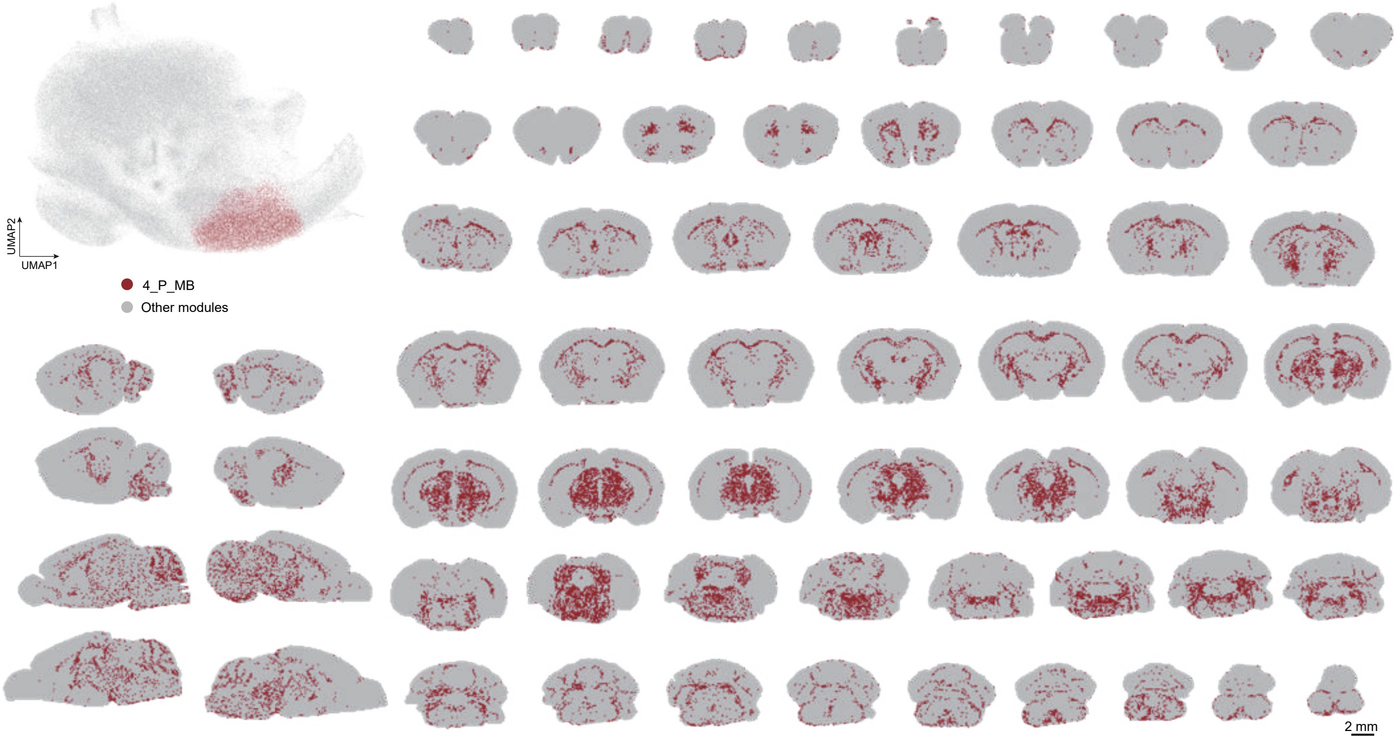


Bi *et al.* Figure S4.

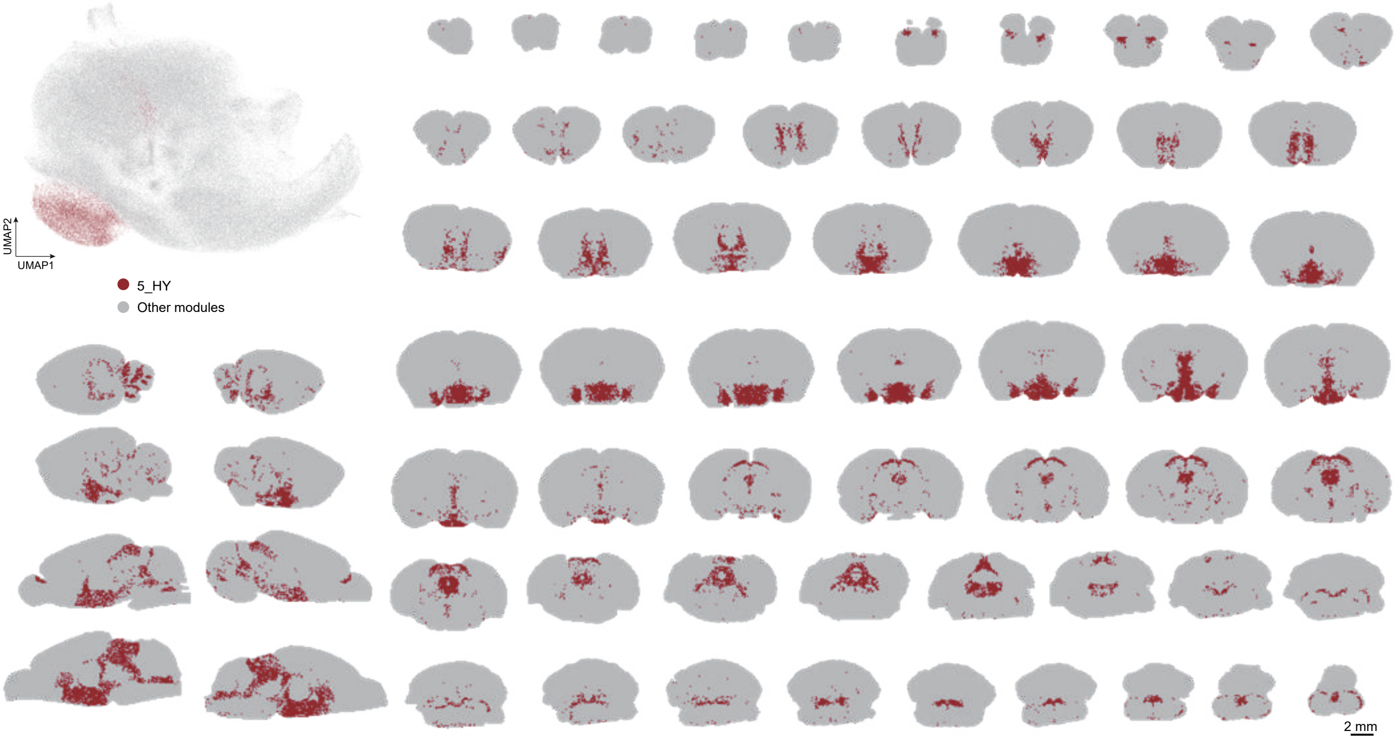


Bi *et al.* Figure S5.

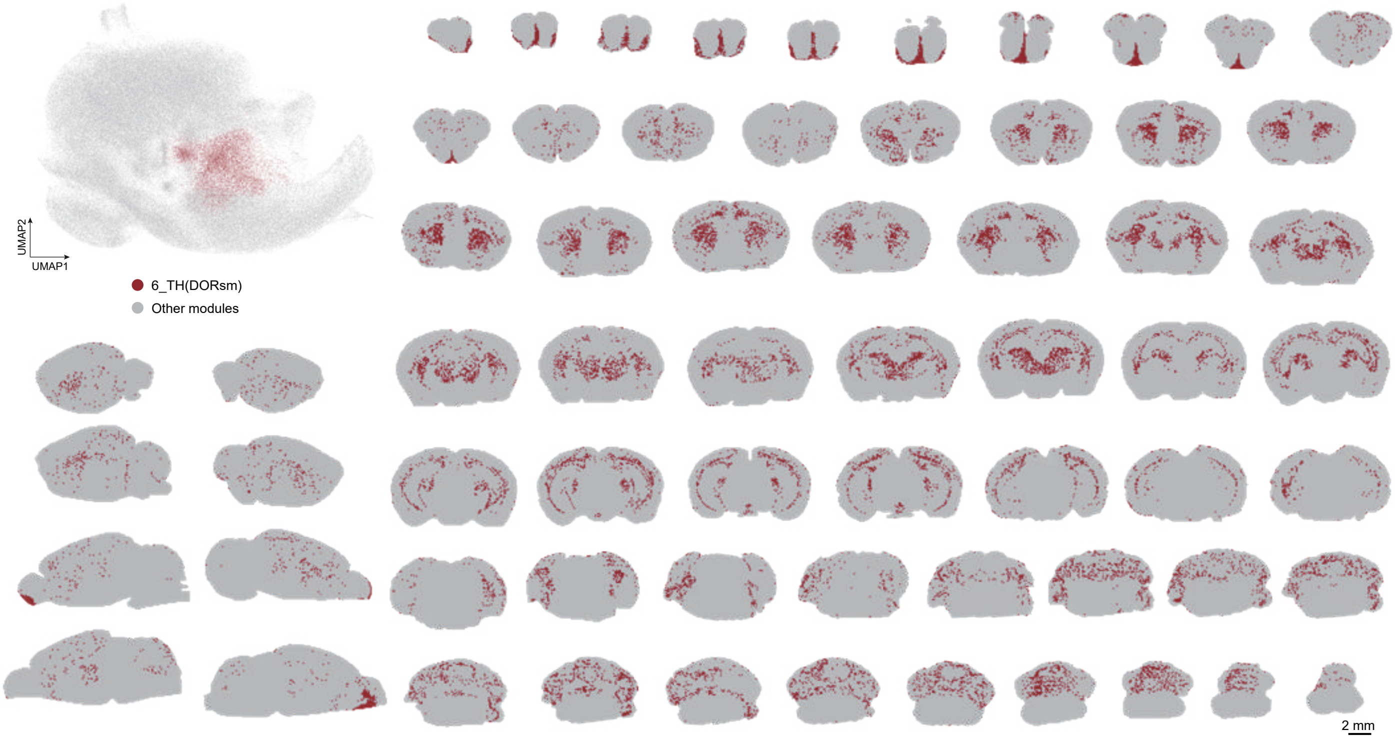



Bi *et al.* Figure S6.

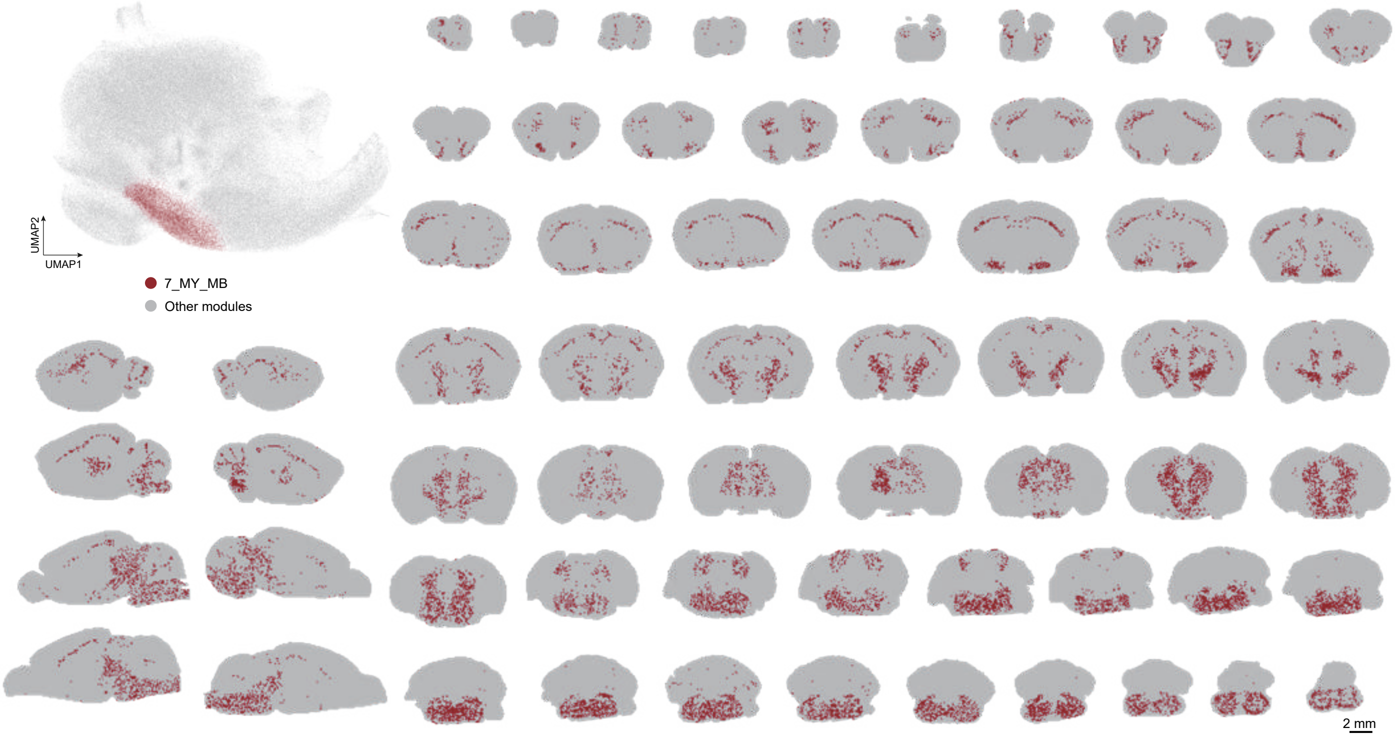



Bi *et al.* Figure S7.

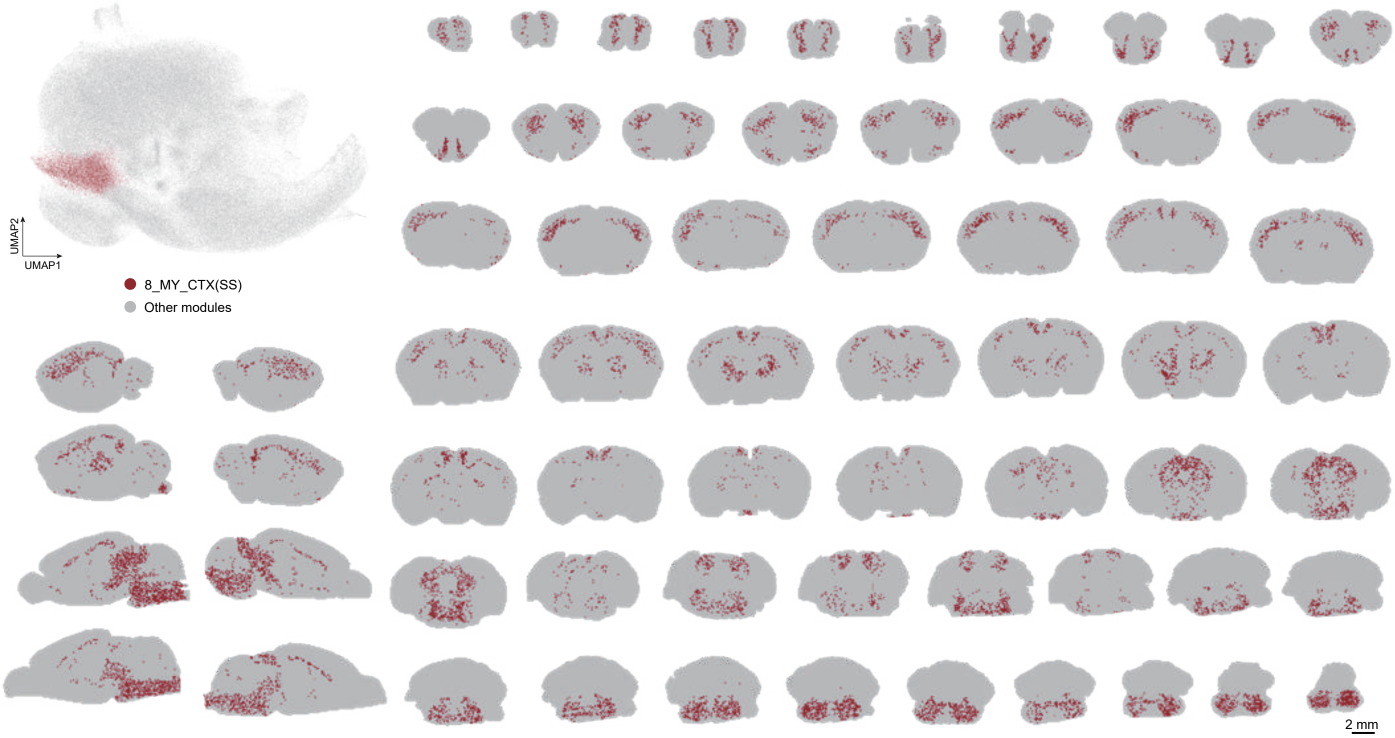


Bi *et al.* Figure S8.

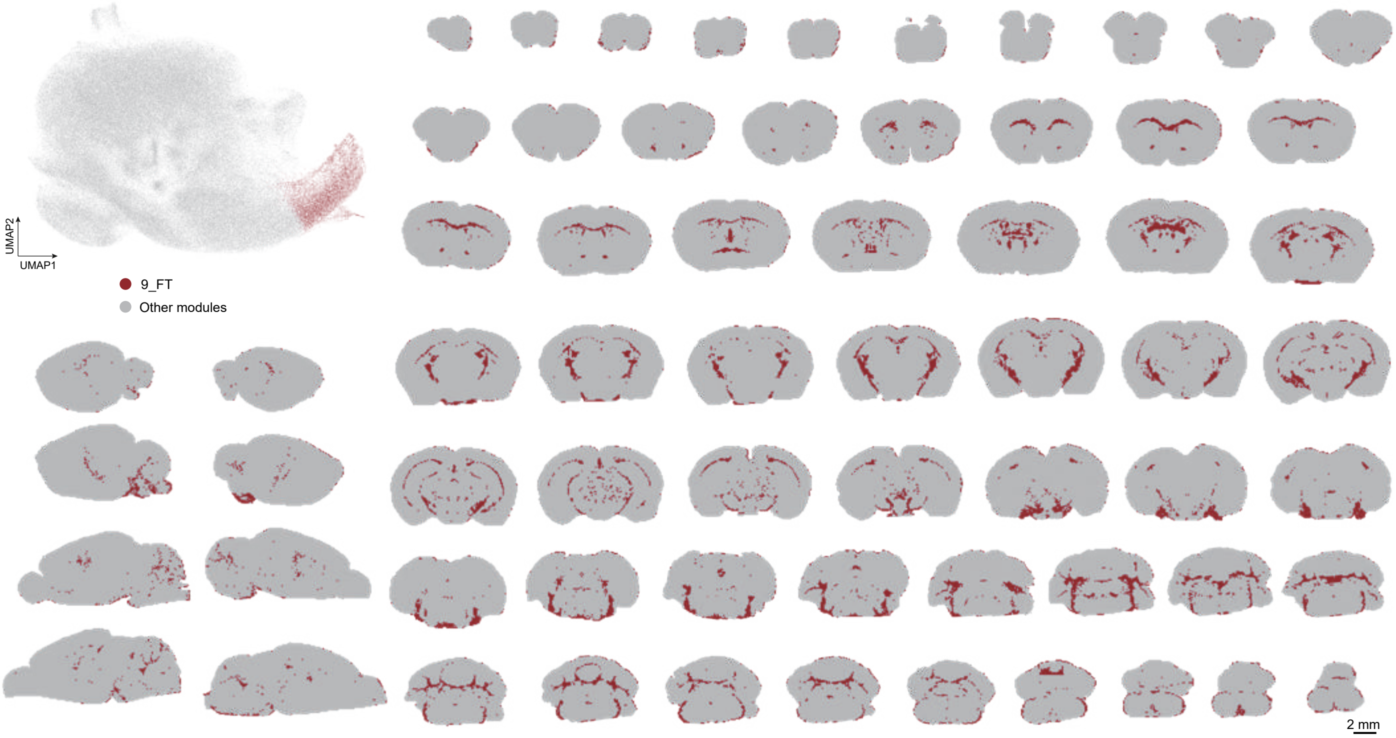


Bi *et al.* Figure S6.

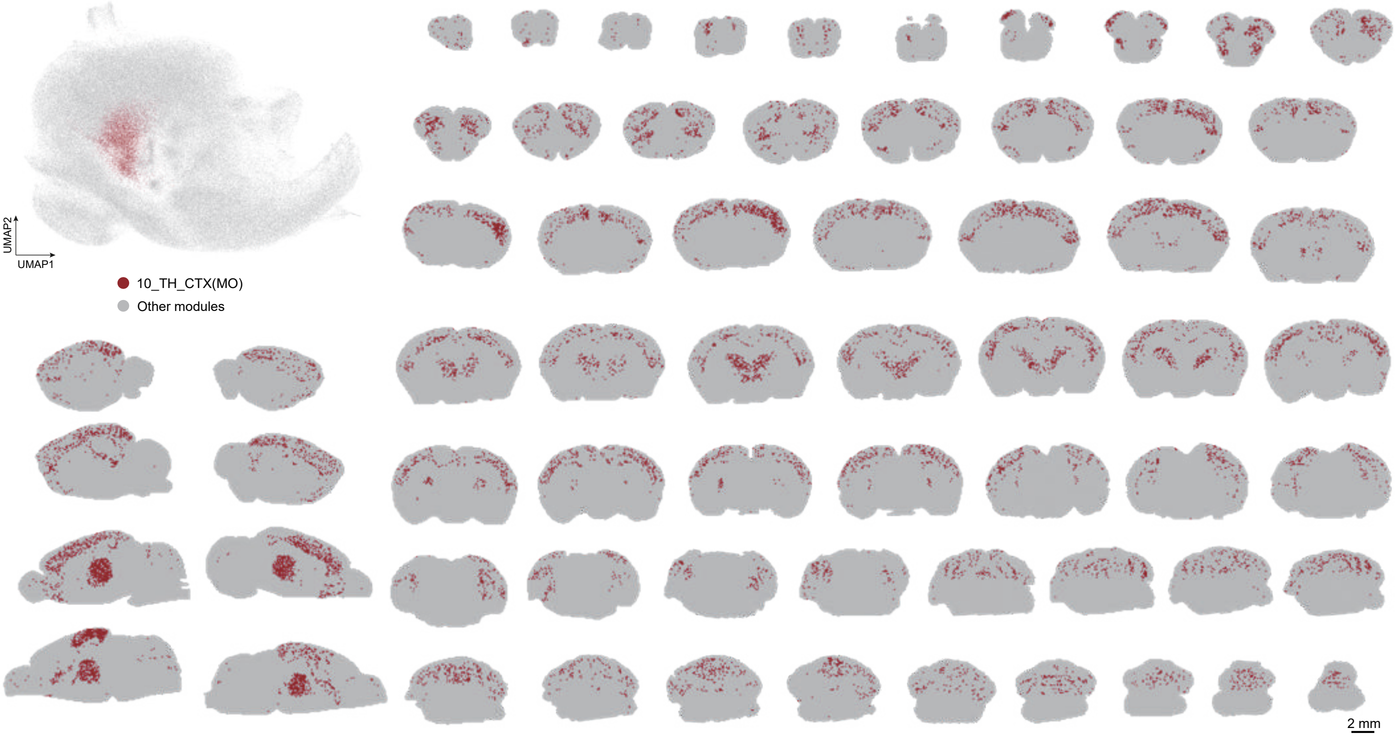


Bi *et al.* Figure S7.

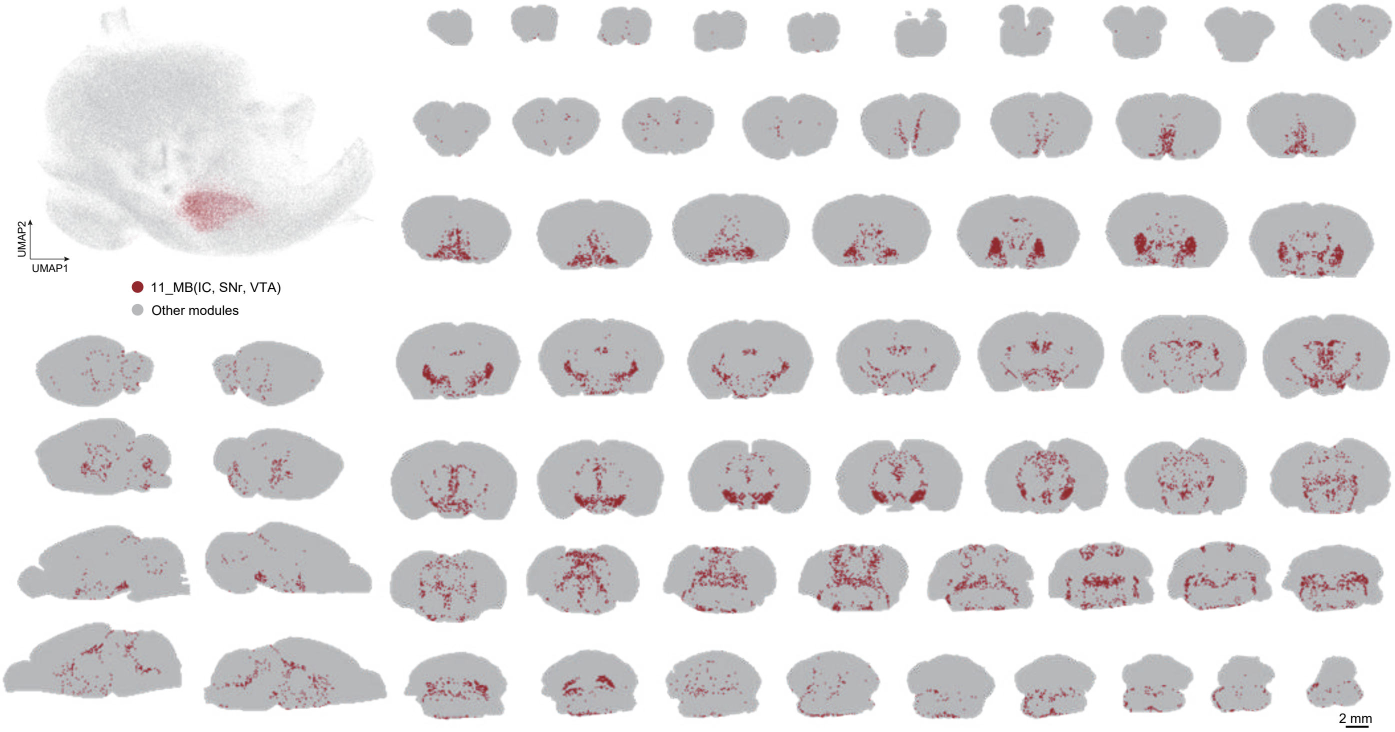


Bi *et al.* Figure S11.

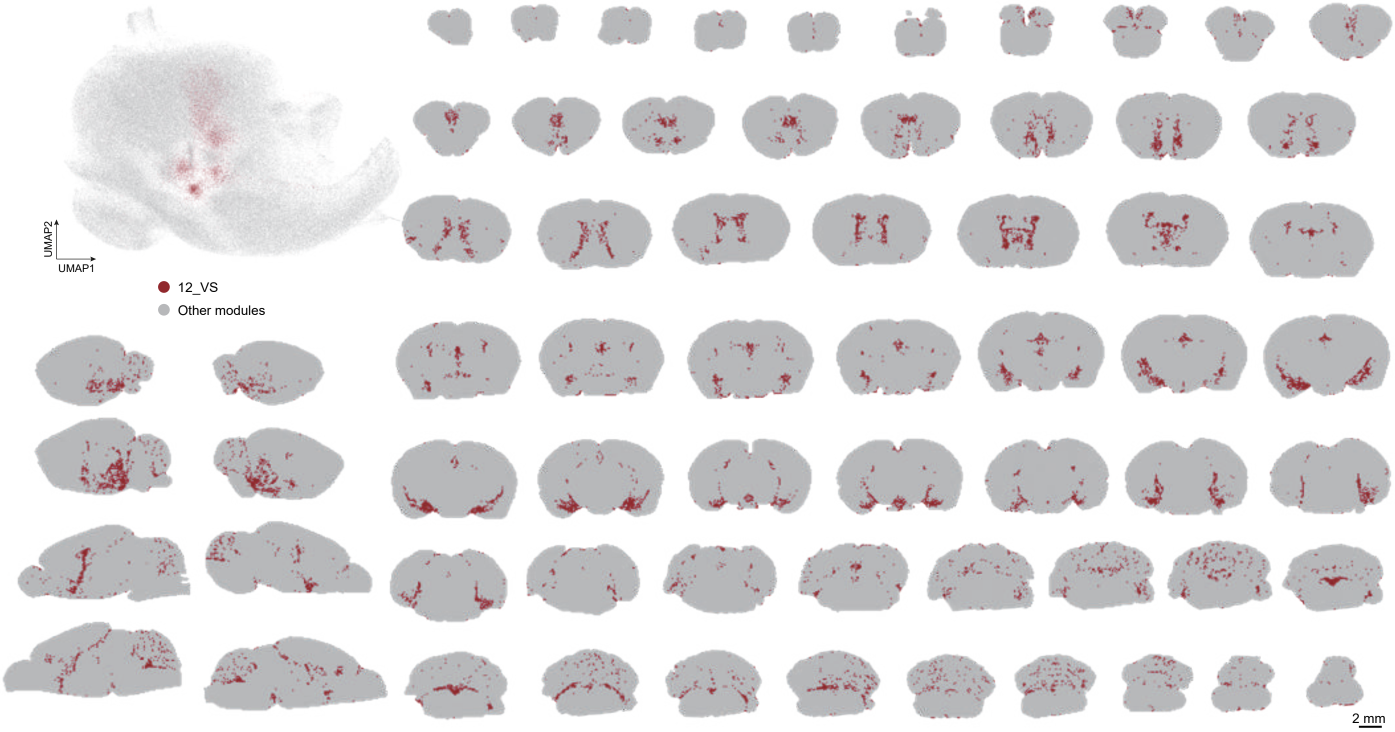


Bi *et al.* Figure S12.

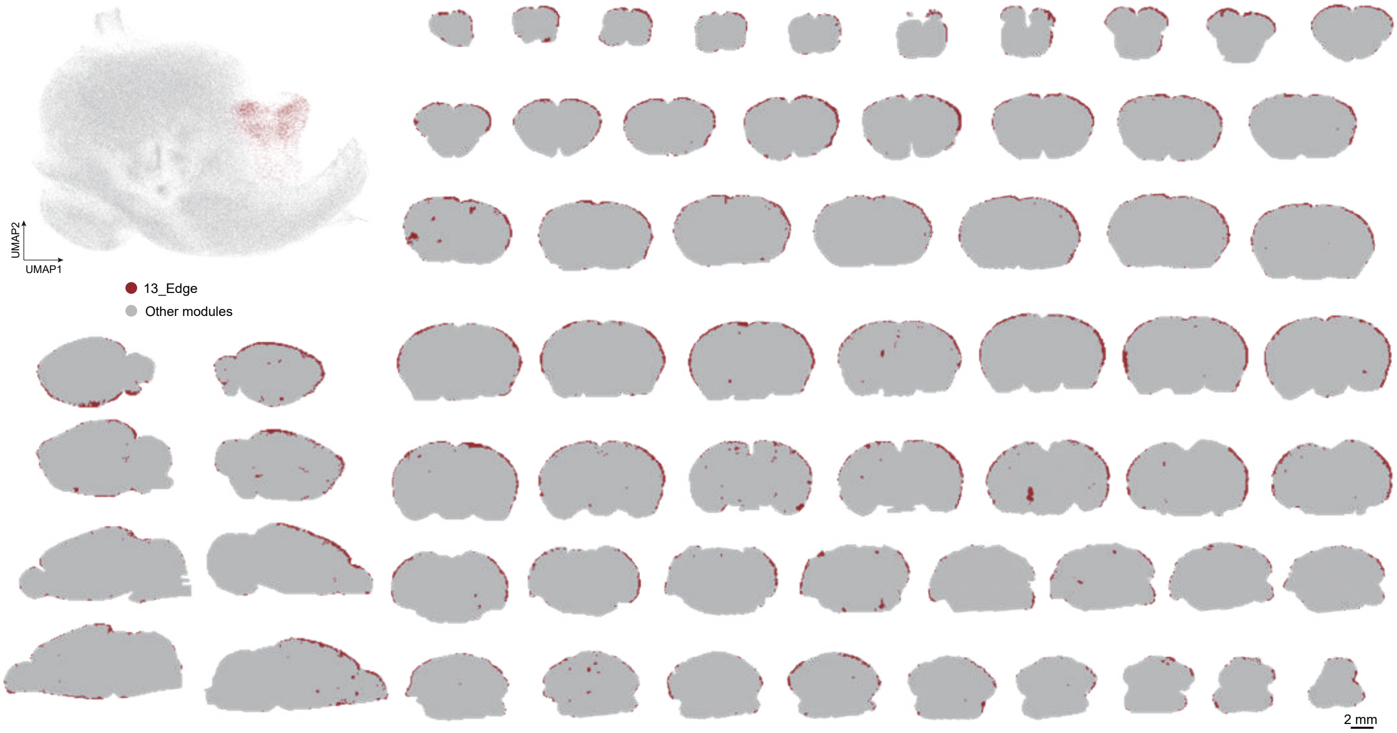


Bi *et al.* Figure S13.

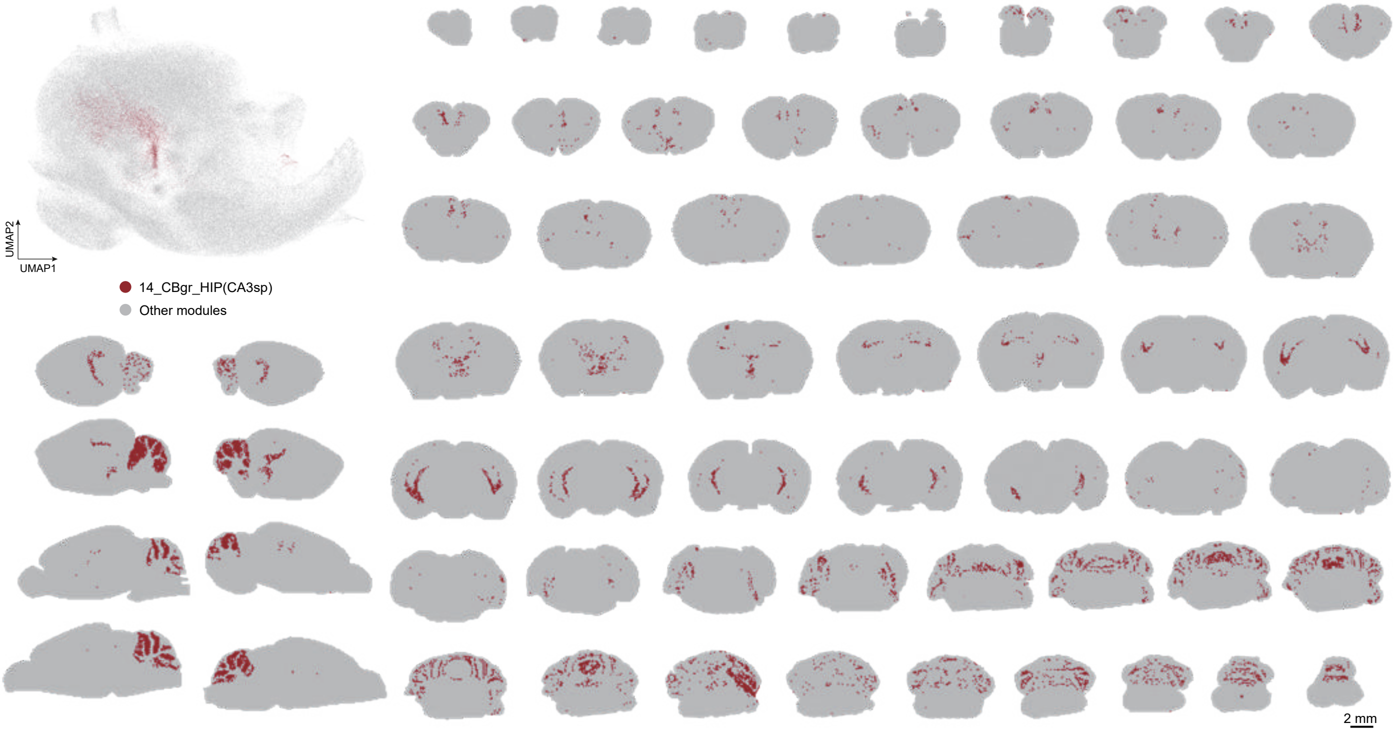


Bi *et al.* Figure S14.

**A**

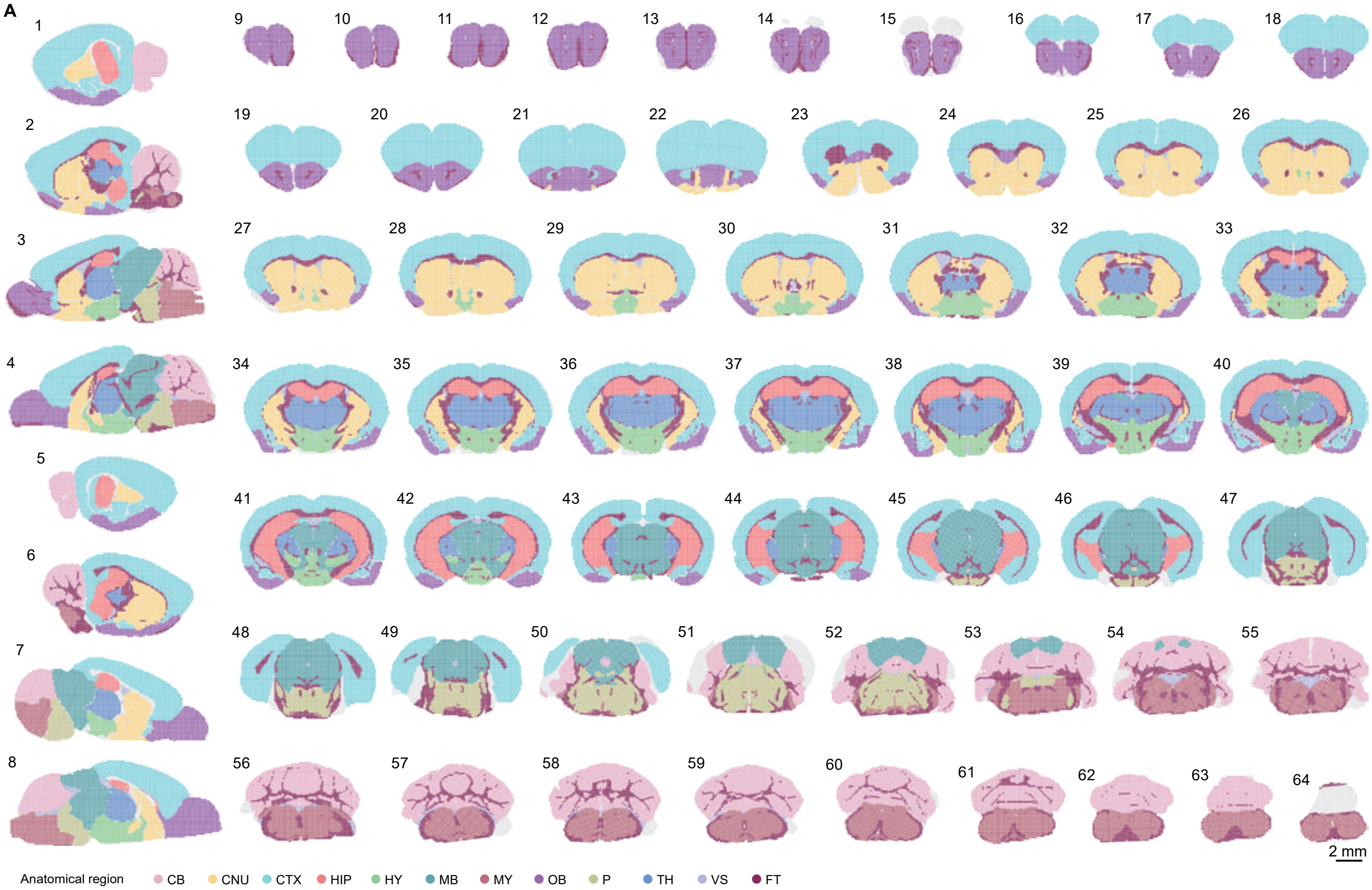


**B**

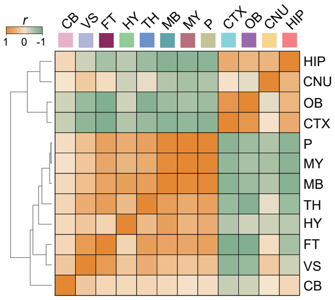


Bi *et al.* Figure S15.

**A**

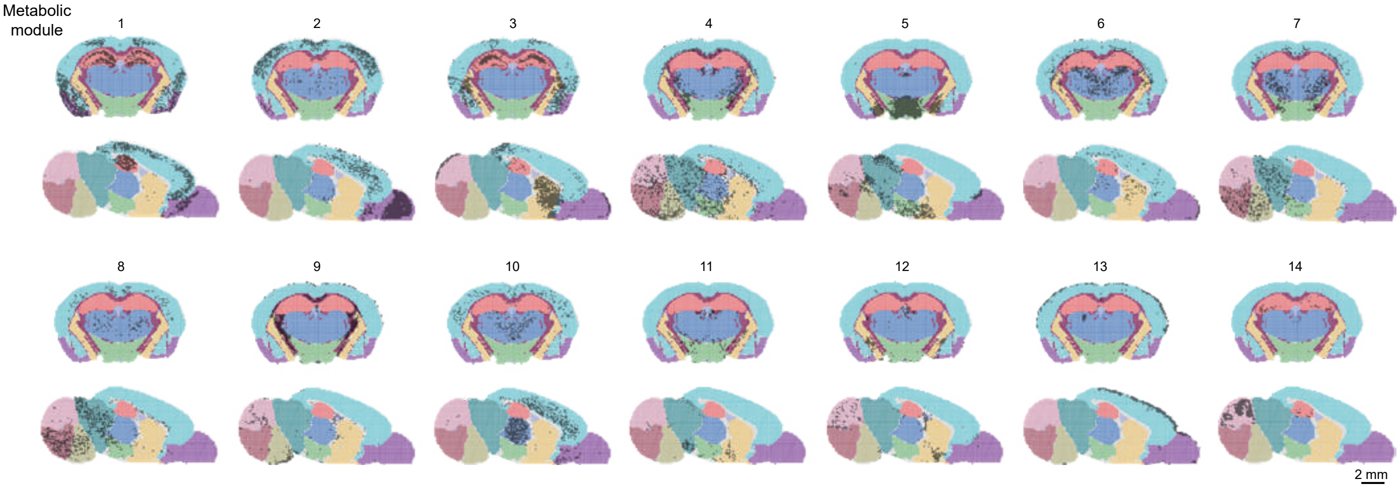


**B**

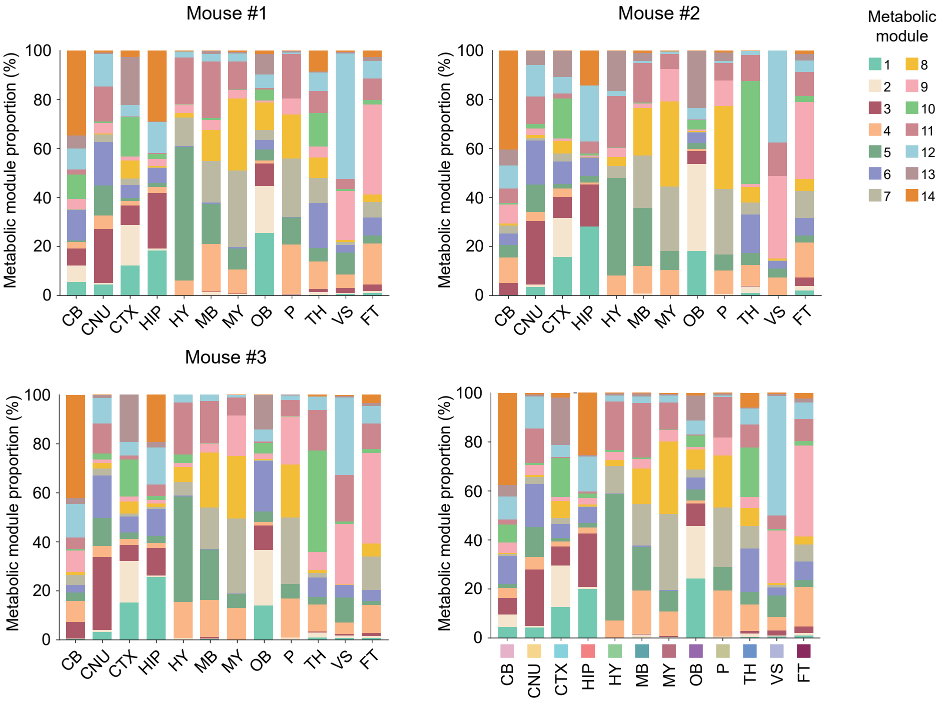


Bi *et al.* Figure S16.

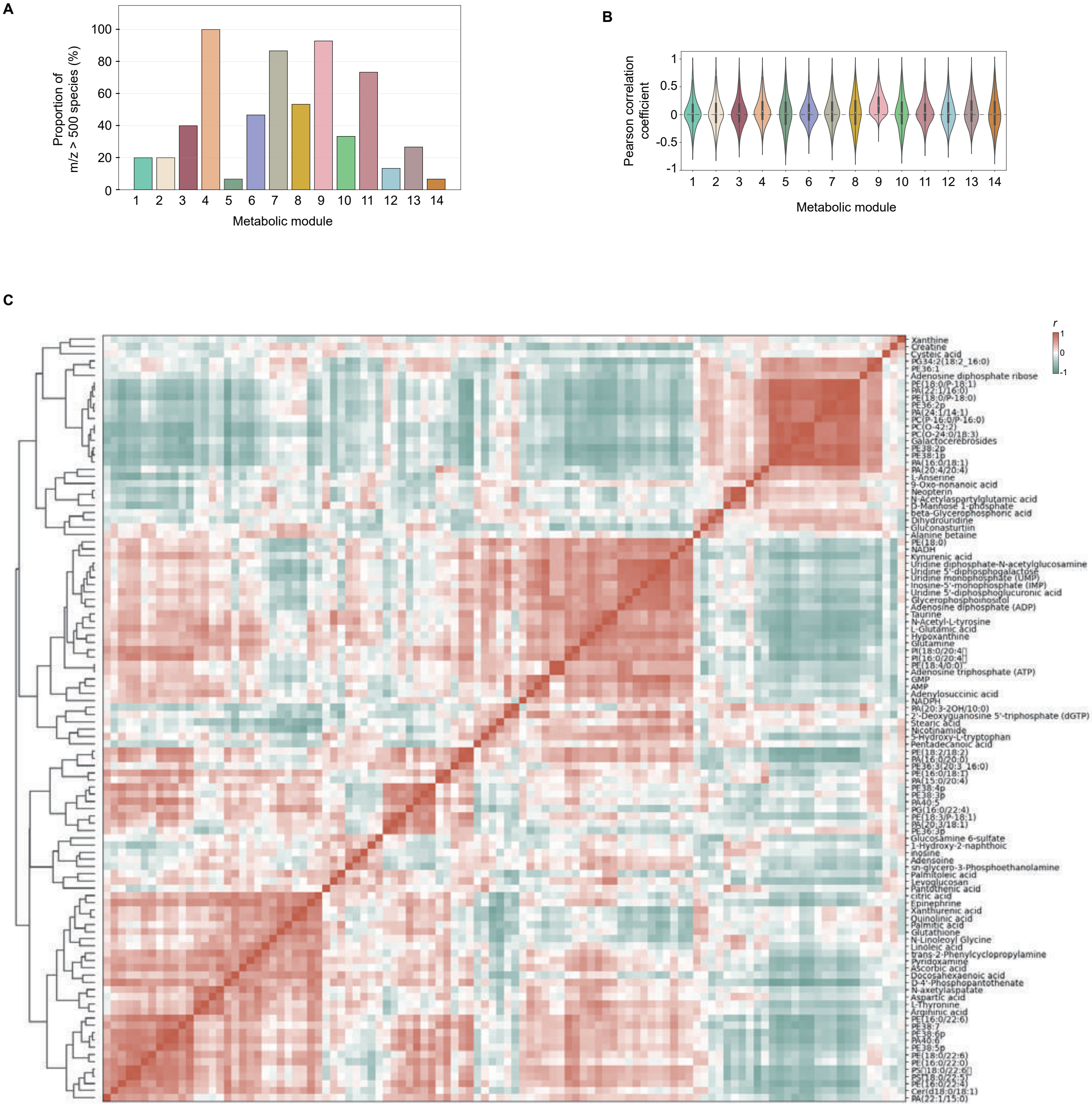


Bi *et al.* Figure S17.

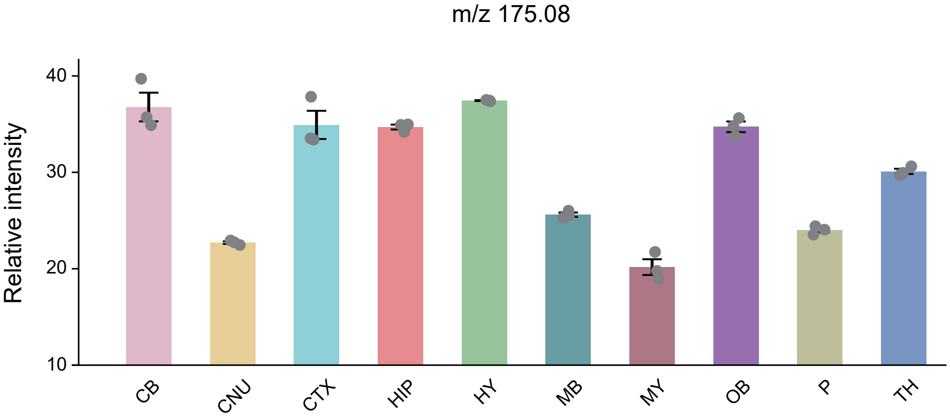


Bi *et al.* Figure S18.

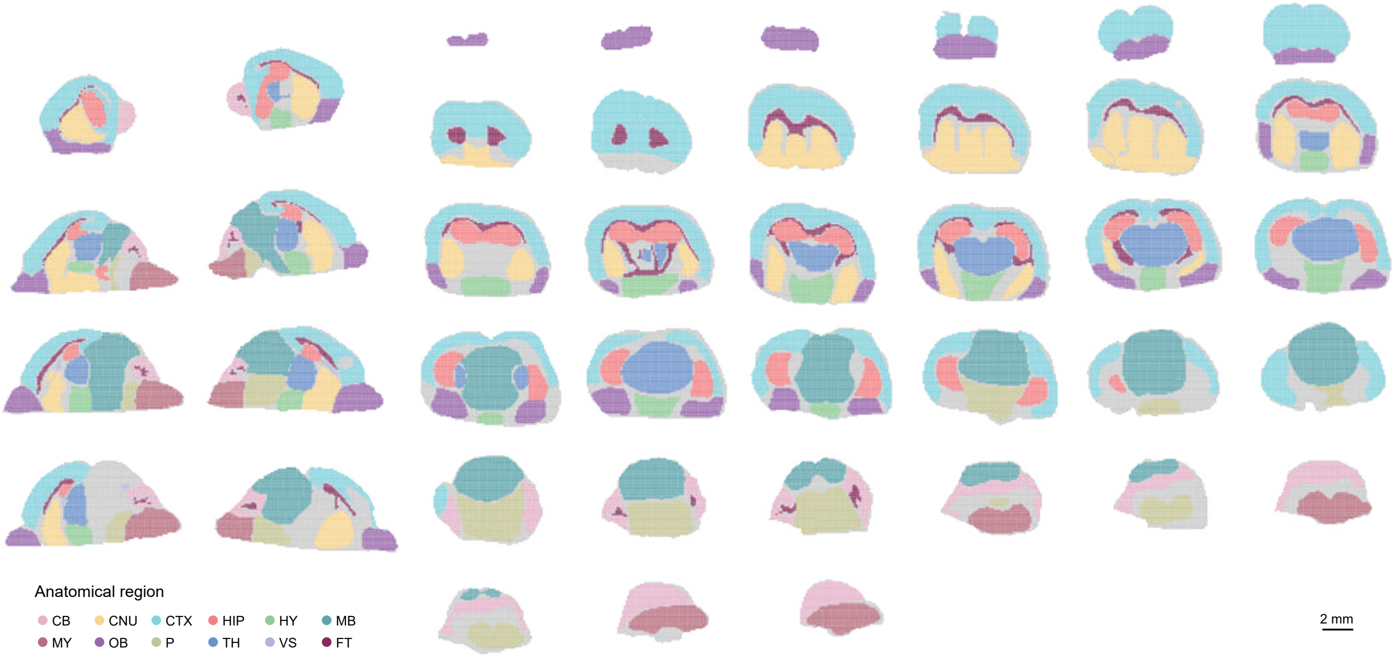


Bi *et al.* Figure S19.

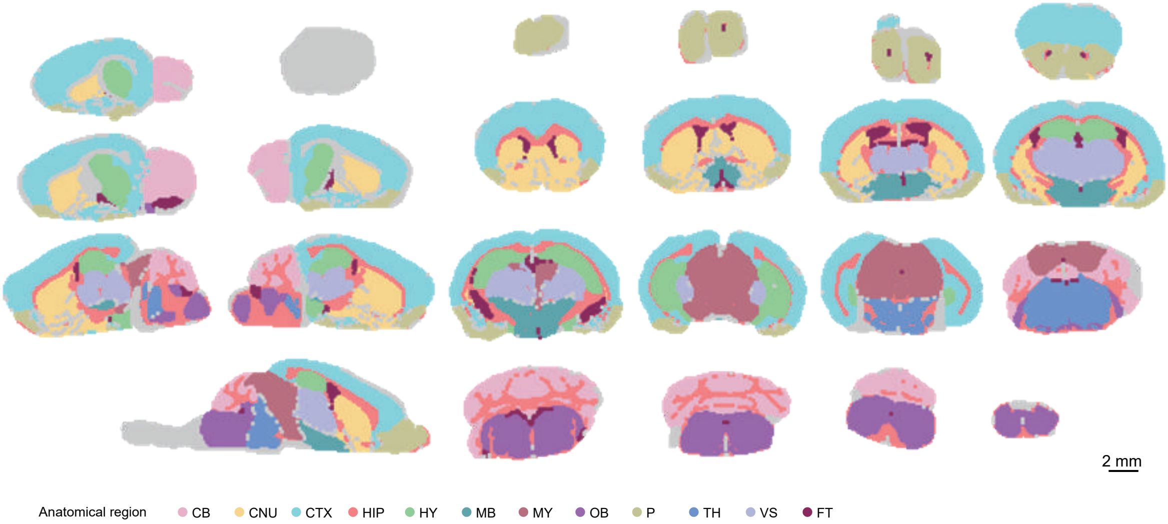


Bi *et al.* Figure S20.

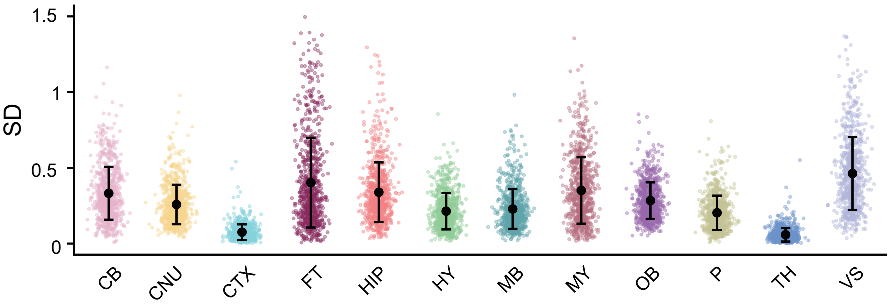


Bi *et al.* Figure S21.

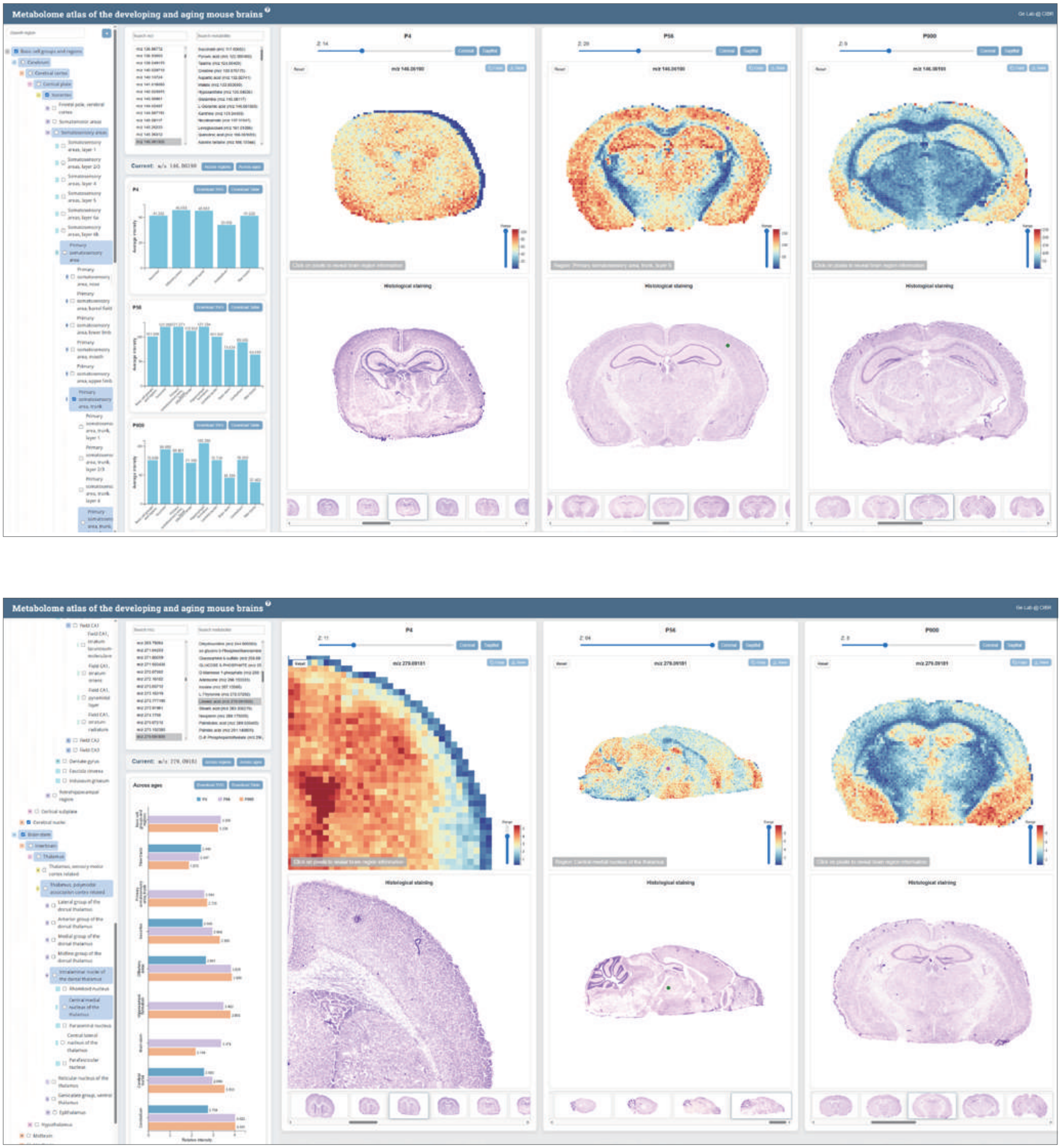


Bi *et al.* Figure S22.
